# Expanding Resin Compatibility for Upright Two-Photon Lithography Systems via Lens-Protective Printing Modes

**DOI:** 10.64898/2026.12.07.771036

**Authors:** Orlando Torres Perales, Målin Schmidt, Zeynab Tavasolyzadeh, Gaurav Dave, Jasmin Aghassi-Hagmann, Christine Selhuber-Unkel, Uli Lemmer, Nils W. Rosemann, Simon Binder

## Abstract

Two-photon polymerization direct laser writing (2PP-DLW) is a high-resolution additive manufacturing technique applied to a broad spectrum of research and engineering fields. In 2PP-DLW a pulsed laser is focused into a photosensitive material to fabricate microscale structures. For high resolution applications, a high numerical aperture microscope objective is immersed in an index-matched resin in the so-called Dip-in Laser Lithography (DiLL) mode. When contact with the resin is not possible, a standard oil-immersion mode is used where the resin and immersion oil are separated using a thin glass slide. This approach allows investigations of printing with novel resins that can potentially damage the objective. To enable the oil-immersion method for 2PP-DLW systems, that natively rely on DiLL printing, we present two objective-protecting strategies: The upward oil-immersion mode is presented for the fabrication of a water-based hydrogel resin. The downward immersion mode is presented for fluorescence- and oil-immersion mode, fabricating microlenses and high aspect ratio pillars as sample structures. For printed microlenses, a surface roughness deviation of less than 6% was achieved compared to state-of-the-art printing modes, and for pillars a relative deviation with respect to their shape of less than 6% is shown. These methods enable current generation 2PP-DLW equipment like the NanoScribe Quantum X system for developing novel, non-fluorescent and unconventional materials.

## 1 Introduction

Over the past decades, additive manufacturing has developed into a versatile fabrication technology capable of producing complex geometries directly from computer-aided design. Among the available high-resolution approaches, two-photon polymerization (2PP) direct laser writing (DLW) has established itself as a key technique for micro- and nanoscale structuring, ranging from biological and medical applications like drug delivery[1, 2, 3, 4], endoscopes for optical coherence tomography [5], studies of cellular confinement and guidance, mechanosensing studies and microneedles [6, 7, 8, 9, 10, 11], organ-on-a-chip [12, 13] as well as microfluidic applications like droplet sorting, mixing and flow control [14, 15, 16], to optical couplers [17], thermoresponsive actuators [18], and microprinting of conductive hydrogels [19]. In 2PP-DLW, a pulsed laser is focused through an objective lens into a suitable, photosensitive material, typically a resin to achieve high resolution microstructures [20]. In the development of the technology, the position of the objective lens in relation to the resin distinguishes the naming of the different fabrication approaches: oil-immersion, DiLL- and wrapped writing mode.

The **oil-immersion mode** used, e.g., in the Nanoscribe Photonic Professional GT systems (PPGT, Figure 1a), allows a simple configuration to separate the objective lens from the photosensitive material with a thin glass slide. This configuration was demonstrated in 2004 by Deubel et al. where a negative tone photoresist was spin-coated on a thin glass slide, and approached with an oil-immersion objective lens inside an inverted microscope from the non-coated side [21]. The strategy separates the photoresist from the objective lens by a glass interface between the lens and the resin, which can lead to distortions of the fabricated structures. The oil-immersion mode is often used when processing novel materials where spontaneous chain polymerization [22] or metallic particle deposition on the objective lens surface [23] could otherwise irreversibly damage the objective lens. Using this printing setup, several materials, applications, and novel chemistry have been developed [24, 25, 26], also allowing for live cell printing [9, 27, 28] or the printing of devices from conductive polymers [29] and of bioresorbable acoustic microrobots [30].

**Figure 1.**
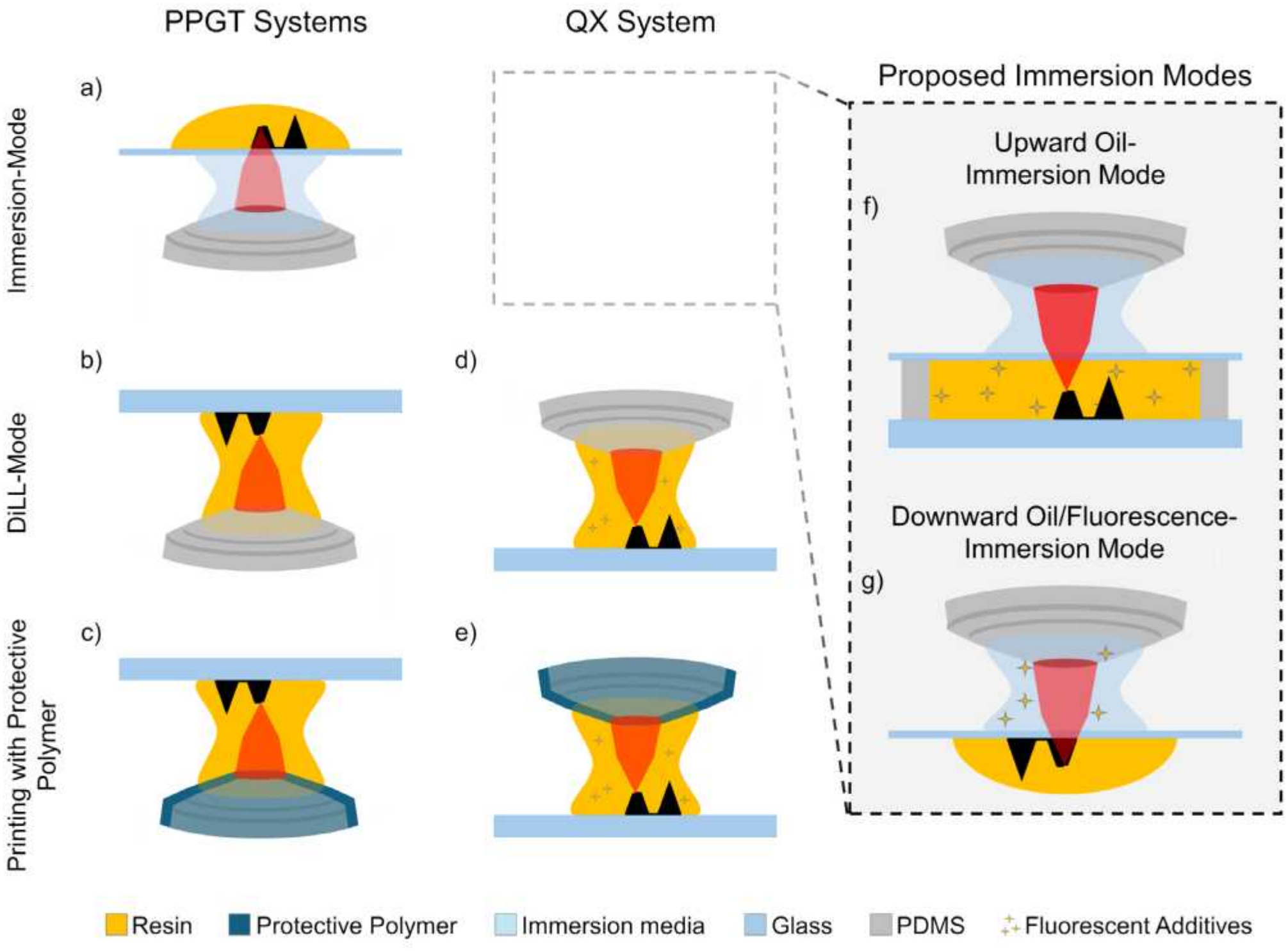
State-of-the-art processes for Nanoscribe Photonic Professional GT/GT2, and Quantum X and print configurations proposed herein: (a) Classic oil-immersion mode utilized in Nanoscribe Photonic Professional GT systems. (b) DiLL-mode utilized in Nanoscribe Photonic Professional GT systems, in which the resin is the immersion medium itself allowing for print heights exceeding the working distance of the objective lens. (c) Wrapped writing mode developed for the PPGT systems utilizing a polyethylene foil for protection of the objective lens. (d) DiLL-mode utilized in QX systems. (e) Printing with a protective adhesive strip presented by Nanoscribe for QX systems. (f) and (g) show the herein proposed lens-protecting printing strategies for the QX system: upward oil-immersion mode (f) and downward oil/fluorescence-immersion mode (g). The illustration depicted in (c) was modified from concepts and data presented in [40], (a), (b), (d) and (e) were adapted by the authors based on the manufacturers manual [42].

The oil-immersion method has been thoroughly extended by researchers who have applied spincoated resists [31], droplets of resin [32], sealed the resin in a sandwich-approach to reduce evaporation [27, 33], and have utilized non-viscous resins [34]. Moreover, directly printing into microfluidic chips is possible through the usage of adapted oil-immersion modes [35, 36, 37, 38]. However, the oil-immersion mode limits the printable structure height due to the working distance of the objective lens and the thickness of the glass slide and the mode can face further limitations in print height due to focusing through already polymerized material.

To overcome these limitations, a dip-in configuration was introduced in 2012 by Bückmann et al. [39], where the resin itself functions as an immersion medium. This approach was later commercialized by Nanoscribe as Dip-in Laser Lithography, often referred to as **DiLL-mode** (Figure 1b). The resin used as an immersion medium requires a certain viscosity, absence of abrasive, corrosive, staining or gelling components and compatibility with non-harsh solvents for resin removal. In this configuration, printing beyond the working distance of the objective lens is achievable, while maintaining sub-micron feature sizes due to reduced aberrations and absence of intermediate interfaces between the laser path and the resin.

In 2022, Toulousse et al. published a **wrapped writing mode** (Figure 1c), where they secured commercially available polyethylene foil with an O-ring to different objective lenses. In this study, the polyethylene foil allowed the printing of custom materials such as an aqueous protein resin, a black epoxy resist and an aqueous silver precursor, while overcoming the print height limitations of the oil-immersion mode. They reported sufficient printability for the investigated materials, and no significant changes in the lateral or axial resolution when using a commercial high resolution and high aspect ratio printing resin (IP-Dip), compared to the DiLL-configuration [40].

In 2021, the company Nanoscribe introduced the Quantum X (QX) system, which is the successor of their PPGT systems. Two key aspects differentiate the devices: The PPGT system is based on an inverted microscope and has a dedicated interface finding device. The QX systems, in contrast, resemble an upright microscope, affecting placing the objective above instead of below the substrate, and by default, a software-based fluorescence or reflection detection is used to find the interface. Therefore, immediate compatibility with lens-protective methods is not guaranteed when the configuration is changed. Moreover, fluorescence interface finder requires a fluorescent resin, while reflection detection is more effective in highly-reflective substrates, whereas thin glass microscope slides have a very low reflectance (below 5%) for the laser wavelength used (780 nm). Other commercial and custom-built 2PP-DLW systems use variations of oil-immersion mode and resist immersion modes, like the vat mode used in the NanoOne system (UpNano, Austria), the localized resin deposition used in the Sonata1000 (Vanguard Automation, Germany) and the Laser Nanofactory (Femtika, Lithuania) where an oil-immersion type approach is used. Therefore, fabrication in an oil-immersion mode for upright systems is not widely demonstrated.

The default configuration for QX systems is the DiLL-mode, shown in Figure 1d. Similar to the mode in PPGT systems, this configuration requires the objective lens to be compatible with the resin. For this reason, straightforward testing of custom materials or direct printing in the presence of cells without moving them along with the objective lens is not directly possible. To overcome this, the QX manual recommends printing with a transparent adhesive strip (Figure 1e) [41]. However, this approach is still not compatible for all resins, since the objective lens protection is not sufficient for resins that might cut, penetrate or dissolve the protective polymer, and hence compatibility needs to be tested prior to printing. In addition, printing with living organisms like cells could lead to biological contamination of the surrounding print environment. While PPGT systems utilize the oil-immersion mode for printing new resins, an equivalently safe approach has not yet been demonstrated for the QX systems.

In this work, we hence propose two new strategies for adapting lens-protecting printing strategies for the upright system QX: The **“upward oil-immersion mode”** (Figure 1f) and the **“downward oil/fluorescence-immersion mode”** (Figure 1g). These methods shall expand the range of materials that can be processed in QX systems, including novel resins, printing abrasive materials, printing materials in the presence of cells and printing low-fluorescence resins, while the target material in both approaches is separated from the objective and resin by a glass slide. These proposed printing strategies are evaluated for their feasibility, quality, and precision. We investigate the printability of non-fluorescent resins and hydrogel inks, and quantitatively evaluate the surface quality for printed microlenses and the relative accuracy for high aspect aspect ratio pillars using commercial resins, and compare them to their equivalent printed structure for conventional oil-immersion.

## 2 Materials & Methods

The implementation and evaluation of these two printing strategies for lens-protected printing are described in the following section, including the 3D models, materials, process parameters, and characterization methods used. The following hypotheses were formulated to assess the effect of the proposed lens-protected printing strategies on 2PP print performance:

1. Lens-protective printing modes can be implemented on the QX system while maintaining good printing fidelity or resolution, that are comparable to or better than state-of-the-art printing modes.
2. The upward oil-immersion mode protects the objective lens from non-commercial materials while maintaining good printability and hence allows for practical material testing.
3. The downward oil/fluorescence-immersion mode enables reliable printing of non-fluorescent materials with automatic interface detection.
4. The print height in the proposed methods is primarily limited by the objective working distance, the glass substrate and printer rather than the immersion method itself.

### 2.1 Print Configurations

The proposed upward oil-immersion mode, downward oil/fluorescence-immersion modes, and the reference printing methods were performed using a 25×, NA = 0.8 immersion objective lens (Zeiss, Germany). This objective was selected to ensure consistent optical resolution and illumination conditions across all experiments and systems, allowing a reliable comparison between print configurations. The 25× objective features a correction collar which is used to compensate the aberrations associated with refractive index mismatch in different types of immersion media. The position of the correction collar was set to glycerin immersion unless otherwise noted.

#### 2.1.1 Upward Oil-Immersion Mode

To facilitate the use of resins that are incompatible with the QX DiLL-mode, the upward oil-immersion mode was developed, as depicted in Figure 1f. In this configuration, the resin is enclosed between two glass slides, where the distance between the slides is defined by a 100 µm thin polydimethylsiloxane (PDMS) spacer. The objective is immersed in immersion oil from the top. The slide facing the objective lens is chosen to be as thin as possible (100 µm), maximizing the available printing height. The structure was printed on the bottom glass slide, thus the printing direction is upwards, towards the objective lens.

For this, a PDMS spacer with a cutout reservoir was made by stamping a rectangular 8 mm × 8 mm hollow-core puncher into a 100 µm thick PDMS sheet (Darwin Microfluidics, France). The PDMS spacer was then placed onto a silanized glass slide. Next, 13 µL of prepared resin was transferred to the reservoir. To seal the reservoir, a glass slide (Marienfeld, No. 1, Germany) was used, and a droplet of immersion oil (Immersol™ 518 F, Zeiss, Germany) was added as immersion medium on top of the slide. The print job file was generated in the standard DiLL configuration settings (upward configuration) using the DescribeX software. A detailed step-by-step workflow can be found in the Supporting Information.

#### 2.1.2 Downward Oil/Fluorescence-Immersion Mode

The downward oil/fluorescence-immersion mode for printing non-fluorescent resins is depicted schematically in (Figure 1g). The difference between the two immersion media is due to the interface finding mechanism: While the downward oil-immersion mode is the well known equivalent to PPGT systems (see Figure 1a), a fluorescent immersion medium (IP-S resin in this work) was chosen as it is already well known to be suitable for the 25× objective lens. A similar fluorescence-immersion mode implementation was implemented by Schmid et al. (2022) where a two-sided lens system was fabricated with IP-S resin as an immersion medium [43].

The sample preparation is similar to the PPGT approach: A thin glass substrate was placed on the sample holder, and resin to be printed was applied on the bottom of the substrate facing away from the objective lens. For the immersion material on top of the slide, standard non-fluorescent immersion oil Immersol™ 518 F or fluorescent IP-S was used depending on whether a fluorescence signal was required. The job files were prepared with DeScribeX using a modified method by changing the printing direction to downwards and adding an offset in the *z*-direction. The step-by-step workflow is explained in the Supporting Information.

#### 2.1.3 Printing Methods for Control Samples

To compare the proposed print configurations, known print strategies were used as references: For the upward oil-immersion mode, reference samples were fabricated with the QX system using the wrapped writing mode as established by Toulouse et al. (2022) [40]. The wrapped writing mode was slightly modified by the utilization of a 1 mm thick PDMS spacer placed on the glass slide to keep a stable resin meniscus. The PDMS spacer was made by mixing Sylgard™ 184 base and crosslinker (Dow, USA) in a 9:1 (w/w) ratio, followed by one hour of degassing and curing at 60 °C for two hours. A round cutout reservoir was made by stamping, using a hollow-core puncher with the diameter of 8 mm. The reservoir was filled with 25 µL of resin. A drop of DI water was placed on the lens, followed by fixing a foil on the objective lens with an O-ring.

For the downward oil/fluorescence-mode, reference samples were printed with the predecessor device PPGT in established configurations with the corresponding immersion medium. To evaluate the oil/fluorescence-immersion mode, control samples with the same resin (IP-Visio or IP-S) were printed in the corresponding immersion mode (as depicted in Figure 1a) using the standard immersion oil Immersol™ 518 F (Zeiss, Germany) or IP-S resin.

#### 2.1.4 Interface Finding

For fluorescence-based interface finding mode, the interface detection in QX systems relies on the fluorescent signal of the resin. Non- or low-fluorescent resins do not present detectable fluorescence and therefore the automatic interface finding fails. The reflective interface finding method overcomes this, and is set by default for standard materials like IP-Visio in the QX systems. This hence can be used to set the interface finding method for general non-fluorescent materials. In more recent versions of DeScribeX, the interface finding method can be manually overridden with a command, as described in the Supporting Information.

For the upward oil-immersion mode experiments with non-fluorescent resins, the interface was found manually as further described in the Supporting Information. For the downward fluorescent-immersion mode, the interface finding was set to the default interface finding method based on fluorescence. For downward oil-immersion mode, the interface finding procedure was set to reflection mode.

### 2.2 3D Models

Four different 3D models have been chosen for showcasing and evaluating the printing modes proposed herein. *Needles* were selected due to their combination of a stable base and a sharp, pointed tip which can elucidate fabrication artifacts along the vertical printing direction. This geometry has broad applications in biomedical applications and has been thoroughly investigated in literature [44]. The *multi-feature test structure* combines features with different geometric properties and printing requirements: Rings with varying wall thicknesses and opening sizes were used to investigate wall fusion and feature separation. Pillars of different diameters were included to assess the fabrication of high aspect-ratio structures and the influence of voxel dimensions on the resulting geometry. Bridge-like structures were incorporated to assess the fabrication of overhangs and the influence of voxel dimensions on the resulting geometry. *Microlenses* provide information about the surface roughness which is a key parameter in the evaluation of polymerized structures and has relevance for industrial and research applications [45]. **Pillars** were used to assess the power loss along the z-axis in downward immersion modes in high aspect ratio (AR) structures. A detailed overview of the dimensions used can be found in the Supporting Information Figure S3.

### 2.3 Investigated Materials and Process Parameters

To increase the adhesion of the different materials printed herein, printing was performed on 30 mm diameter, 170 µm thick silanized borosilicate glass slides as described in the Supporting Information.

#### 2.3.1 PEGDA resin

Printing self-prepared formulations with unknown compatibility towards the objective lens or a polymer film is challenging due to an additional step of polymer testing prior to printing. In this study, Polyethylene glycol diacrylate (PEGDA) was used as a well-established lithographic resin to represent a non-commercial photo-curable formulation with tunable properties, biocompatibility, and ease of photopolymerization [46, 47]. In addition, PEGDA was selected as the printing material because it combines the characteristics of a hydrogel in the hydrated state with excellent structural stability in the dry state [48]. This allows the PEGDA structures to largely retain their geometry after drying, facilitating handling and microscopic characterization while minimizing drying artifacts [49]. The resin was prepared by dissolving lithium phenyl-2,4,6-trimethylbenzoylphosphinate (LAP, Sigma Aldrich, USA) in Milli-Q water at a concentration of 0.17 M. Next, the LAP stock solution was added to the PEGDA (MW 700, Sigma Aldrich, USA) at a final LAP concentration of 2 wt. %, based on the PEGDA amount in the precursor solution. It was stirred at room temperature for 1 h prior to printing. For the Rhodamin incorporated PEGDA solution (see Supporting Information), aq. acryloxyethyl thiocarbamoyl Rhodamine B solution (4 mg mL^−1^ in Milli-Q water, Polysciences, USA) has been added to the precursor solutions at 10 wt. %. The PEGDA print job file was prepared according to Table 1 and PEGDA samples were developed in DI water at 30 °C for 10 min.

**Table 1.**
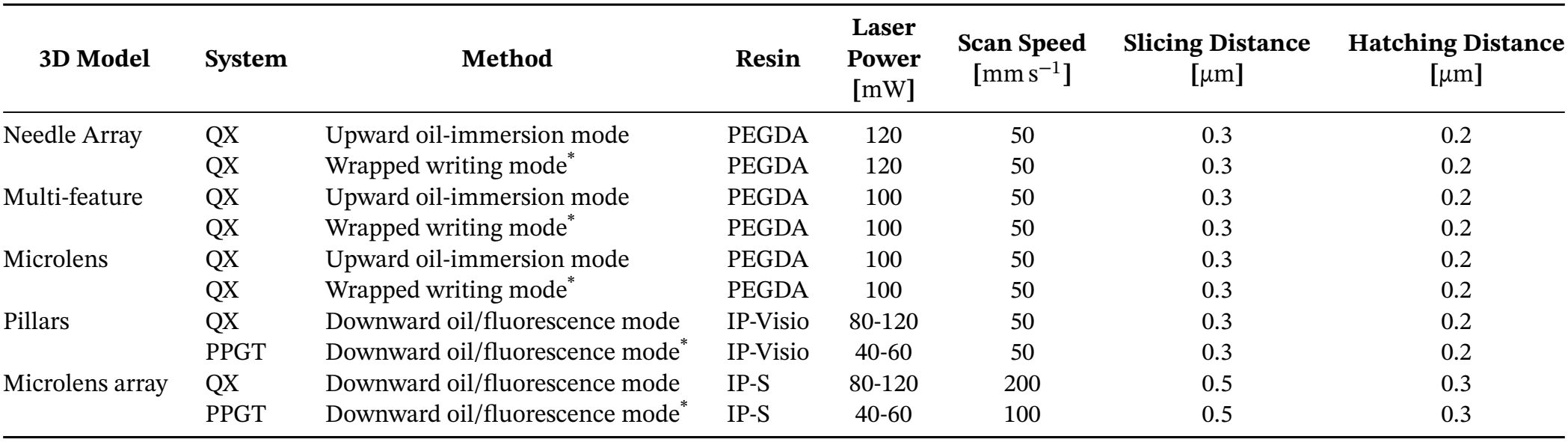
Overview of methodology used to analyze the proposed oil-immersion and fluorescence-immersion modes for QX systems and the respective control modes on QX, PPGT, and PPGT2 systems. Symbol ^*^ indicates a control sample.

| **3D Model** | **System** | **Method** | **Resin** | **Laser Power** [mW] | **Scan Speed** [mm s<sup>−1</sup>] | **Slicing Distance** [μm] | **Hatching Distance** [μm] |
|---|---|---|---|---|---|---|---|
| Needle Array | QX | Upward oil-immersion mode | PEGDA | 120 | 50 | 0.3 | 0.2 |
|  | QX | Wrapped writing mode<sup>*</sup> | PEGDA | 120 | 50 | 0.3 | 0.2 |
| Multi-feature | QX | Upward oil-immersion mode | PEGDA | 100 | 50 | 0.3 | 0.2 |
|  | QX | Wrapped writing mode<sup>*</sup> | PEGDA | 100 | 50 | 0.3 | 0.2 |
| Microlens | QX | Upward oil-immersion mode | PEGDA | 100 | 50 | 0.3 | 0.2 |
|  | QX | Wrapped writing mode<sup>*</sup> | PEGDA | 100 | 50 | 0.3 | 0.2 |
| Pillars | QX | Downward oil/fluorescence mode | IP-Visio | 80-120 | 50 | 0.3 | 0.2 |
|  | PPGT | Downward oil/fluorescence mode<sup>*</sup> | IP-Visio | 40-60 | 50 | 0.3 | 0.2 |
| Microlens array | QX | Downward oil/fluorescence mode | IP-S | 80-120 | 200 | 0.5 | 0.3 |
|  | PPGT | Downward oil/fluorescence mode<sup>*</sup> | IP-S | 40-60 | 100 | 0.5 | 0.3 |

#### 2.3.2 IP-Visio resin

IP-Visio is a resin available from by Nanoscribe that is non-cytotoxic and has low autofluorescence, making it a good candidate for cell biology, tissue engineering and biomedical devices [50]. Most important during printing, low autofluorescence means that interface finding in the QX system is only possible in reflection mode. The refractive index has been thoroughly investigated in the literature, most recently by Schmid et al. [51]. Regarding autofluorescence properties, IP-Visio was analyzed by Rosenbohm et al. [50]. It was shown to have much lower fluorescence compared to IP-S in a ratio of over two orders of magnitude. The 3D models from IP-Visio were fabricated with the parameters listed in Table 1. Printed structures were developed by immersion in propylene glycol methyl ether acetate (PGMEA) for 20 min followed by immersion in isopropyl alcohol (IPA) for 5 min and then stored in dry condition.

#### 2.3.3 IP-S resin

As introduced earlier, IP-S was used as the immersion medium for the downward fluorescence-immersion mode. In addition, IP-S is also used as a comparison material to IP-Visio. The refractive index of IP-S has been thoroughly investigated in the literature, most recently by Schmid et al. [51]. The aberrations affecting resolution introduced in one- and two-photon microscopy have been well established in the literature, both theoretically [52] and some recent progress in modeling and optimizations directly related to two-photon lithography for metasurfaces, related to the numerical aperture, and by extension, the refractive index of the medium have been investigated. [53]. In addition, IP-S is known to have a strong fluorescence in the visible range [50]. Printing parameters for IP-S can be found in detail in Table 1. In the table, PPGT includes structures fabricated in PPGT and PPGT2 devices unless otherwise noted. Additionally, the laser power values for the PPGT systems are given as calculated for a maximum available laser power of 66 mW as shared by the manufacturer of the system. Printed structures were developed by immersing in PGMEA for 20 min followed by immersion 5 minutes in IPA and then stored in dry condition.

### 2.4 Characterization of Printed Structures from Different Print Configurations

To analytically evaluate the influence of the proposed printing configurations based on the fidelity, quality (including potential artifacts) and accuracy of the fabricated 3D-printed structures, characterization was performed using two complementary techniques: Scanning Electron Microscopy (SEM) and Confocal Metrology (CM).

#### 2.4.1 SEM Imaging

To analyze structural fidelity, surface characteristics and the overall effect of printing configuration, micrographs were taken using a Scanning Electron Microscope (SEM) (Supra v55, Carl Zeiss, Germany). All samples were sputtered with a 20 nm gold layer prior to imaging to avoid charging. The micrographs were recorded using acceleration voltages between 1.5 kV and 2 kV depending on the structure properties at 0° and 30° and at a relative rotation of 0° and 45° to obtain isometric views of the structures and compare them qualitatively in respect to the printing configuration used. For the pillar arrays, a magnification of 208× and a working distance of 7.1 mm were chosen, obtaining a pixel ratio for SEM image of 1.9 pixels per micrometer.

#### 2.4.2 Image Analysis

To quantitatively compare the diameter of the fabricated pillars to the designed diameter of the 3D structure, SEM micrographs of the pillars were further evaluated using Fiji analysis software [54]. Pixel color artifacts from the TIF format of the SEM image were removed by applying an RGB-mode image setting. To analyze the diameter of the pillars, the default edge-finder algorithm was used. The diameter was evaluated by selecting the visible top of each pillar and approximated to an oval shape and using the horizontal diameter of the oval to compare the diameters for each printed height. The fidelity was evaluated by introducing a relative accuracy *Q* = 1−(|*D* − *d*| /*D*), which correlates the designed radius of the pillar *D* to the fabricated radius of the pillar *d*.

#### 2.4.3 Surface Analysis via Confocal Metrology

Confocal metrology (MarSurf CM Explorer, Mahr, Germany) was used to evaluate the surface properties of the multi-feature test structures and microlens arrays in respect to the used printing methodology. For the microlens analysis, single lenses were selected from the microlens arrays and were analyzed using a 100× objective lens with the highest available resolution calculated to be 0.3 µm. The images were then extracted from the confocal report and processed in the Gwyddion software [55] to reconstruct the surface of the structures.

## 3 Results & Discussion

The upward oil-immersion mode and downward oil/fluorescence-immersion mode were evaluated through a series of printing experiments. In addition, operational constraints were examined for each method. The results of the proposed modes are presented in separate sections. The advantages, limitations, and potential applications of each are then discussed.

### 3.1 Upward Oil-Immersion Mode

To determine if the upward oil-immersion mode yields the aimed structural design in comparison to the standard wrapped writing printing modes, the SEM micrographs of the structures fabricated with PEGDA are shown in Figure 2. The upward oil-immersion mode has preserved the structural stability of the needle tips and the conical shape is preserved across samples and substrates, as portrayed in an exemplary micrograph in Figure 2b. However, the wrapped writing mode exhibits sharper and taller needles as observed in Figure 2c. Thus, the upward oil-immersion mode demonstrates reproducible fabrication outcomes for needle arrays. Further SEM micrographs are shown in the Supporting Information.

**Figure 2.**
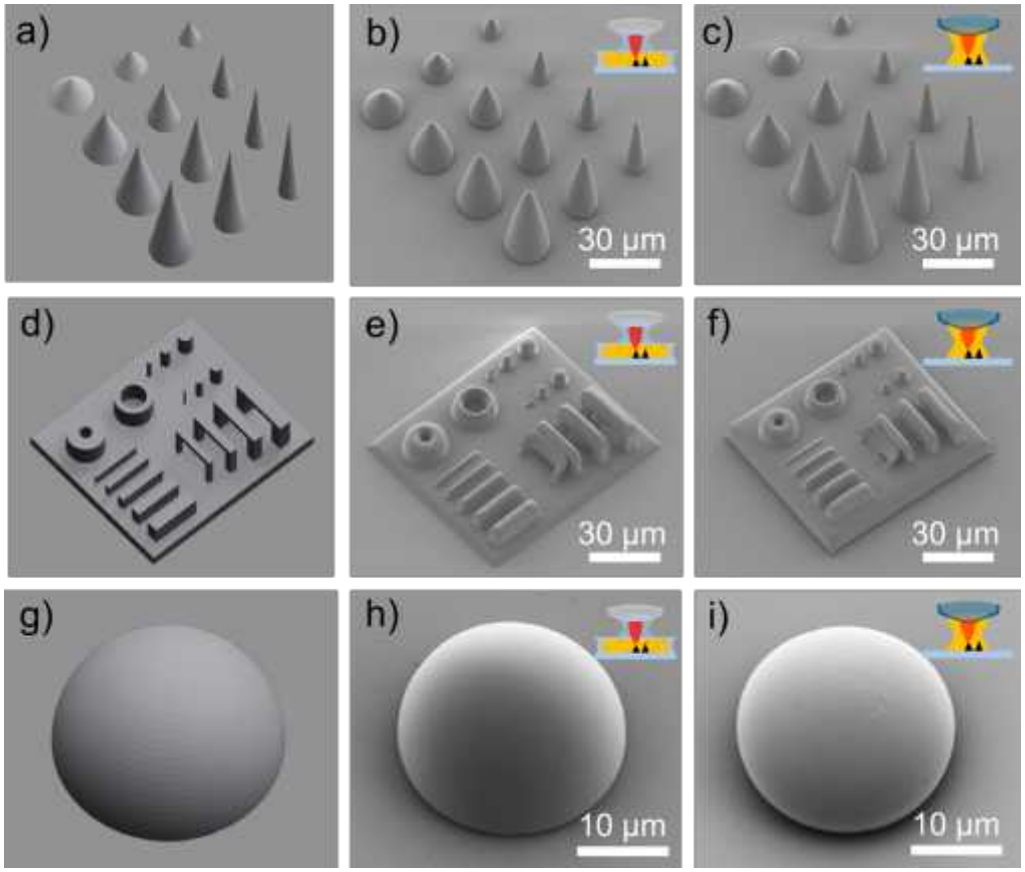
(a) 3D design of a needle array, with the corresponding SEM micrographs of PEGDA fabricated structures using (b) upward oil-immersion mode and (c) wrapped writing mode. (d) 3D design of the multi-feature test file, with the corresponding SEM image of PEGDA fabricated structures using (e) upward oil-immersion mode and (f) wrapped writing mode. (g) 3D design of the microlens, with the corresponding SEM image of PEGDA 2PP printed structures using (h) QX oil-immersion mode and (i) wrapped writing mode. For each condition at least three samples were fabricated and characterized by SEM.

The multi-feature test structure elucidates more information for complex structures (Figure 2d). Pillars of incremental diameters were included in the multi-feature test structure to assess the fabrication of high aspect ratio (AR) structures ranging from 1:10 to 6:10. In contrast to the needle array, in the upward oil-immersion mode, the most challenging 1 µm and 2 µm diameter pillars (Figure 2e) are observable, while in the structures fabricated with the wrapped writing mode, the thin pillars are almost not visible. The SEM micrographs of overhanging bridges in Figure 2e-f present the collapsing of the 2 µm thickness bridge. As depicted in Figure S1j, the lack of stability is due to the development process and hydrogel nature of PEGDA. In general, the bridges produced with upward oil-immersion mode have resolved the feature separation from the substrate to a greater extent most likely due to a smaller voxel size compared to wrapped writing mode for the 5 µm wide overhang bridge, which can be qualitatively assessed by the height of the overhanging feature. Printing walls with varying rectangular thicknesses from 5 µm to 9 µm using upward oil-immersion mode leads to an improved dimensional fidelity and more accurate reproduction of the designed width dimensionality in comparison to wrapped writing mode. The rings comparing wall thickness and opening sizes of 5 µm and 10 µm allow us to investigate wall fusion through the structural stability of the PEGDA material. A clear retained opening of the ring structures with unintended wall fusion in both printing modes is observed. A reproducible spacing of walls or ring structures in the field is of interest for e.g. cell studies [56]. Furthermore, the fabricated microlenses are depicted in Figure 2h and i. The SEM image confirms a smooth, continuous surface and a well-defined circular base. No major cracks, pores, or delamination are observed, indicating good structural integrity following 2PP-DLW polymerization. Supporting Information S8 and S9 show the repeatable results obtained for wrapped writing mode and upward oil-immersion mode, respectively.

The findings from the SEM micrographs are supported by the 3D topography measured by CM height measurements in Figure 3a. The dimensions, height and solid base printing quality is comparable between the reference wrapped writing mode and the presented upward oil-immersion mode. The confocal reconstruction of the upward oil-immersion mode printed microlens is in good agreement with the SEM observations (Figure 3c). In that, it indicates a continuous hemispherical height profile and no kurtosis or skew of the profile. The nearly concentric height distribution indicates a uniform surface curvature and good geometric fidelity. Moreover, the absence of abrupt height discontinuities in the confocal metrology measurement confirms the high surface quality as seen in the SEM image. The wrapped writing mode microlens depicts a possible surface detachment (see Figure 2i) with a less symmetric apex and less uniform radial height distribution as shown in Figure 3d. The upward oil-immersion mode microlens possesses higher geometric fidelity to the intended hemispherical design. The surface roughness of the microlenses is comparable between the upward oil-immersion mode and the wrapped writing mode with a slightly higher roughness *R*_*a*_ of 21 nm compared to the reference.

**Figure 3.**
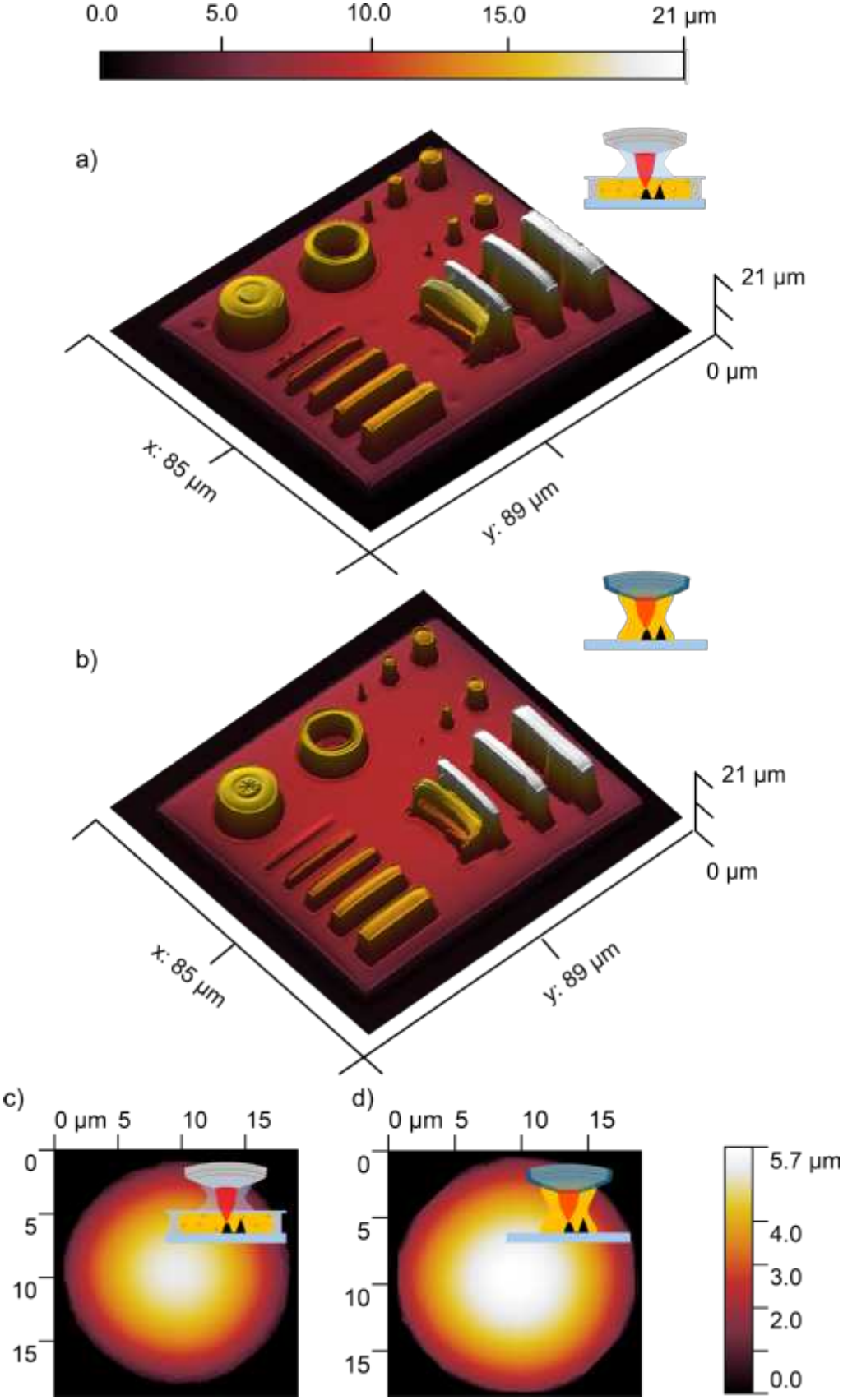
(a) Confocal metrology of PEGDA fabricated multi-feature structure using upward oil-immersion mode and (b) wrapped writing mode. Confocal metrology of PEGDA fabricated microlens using (c) upward oil-immersion mode and (d) wrapped writing mode. The color bar represents the height in the confocal metrology measurement.

Higher design fidelity of the 1 µm diameter pillars, as well as complex structural integrity, dimensional accuracy, and reliable fabrication of microlenses, walls and bridges were consistently observed for all print sets of the upward oil-immersion mode.Supporting Information Figure S4-S6 show the confocal metrology reports of selected fabricated structures.

### 3.2 Downward Oil/Fluorescence-Immersion Mode

Figure 4 shows the comparison between microlenses fabricated in the downward oil-immersion and downward fluorescence-immersion mode. The SEM micrographs shown in Figure 4a, c, e and g show that the microlens shape is comparable between printing methods, which indicates that the newly introduced QX method works reliably. The main difference between the downward oil- and fluorescence-immersion mode is clearly observable on the surface of the microlenses. The downward oil-immersion mode shows more pronounced voxel lines of the hatch lines, while the fluorescence-immersion mode shows less defined voxel lines for all resins. This could be attributed to small differences between the objective lenses used for the fabrication, which may lead to a small difference in the refractive index adjustment ring of the objective lens, which controls the shape of the voxel through aberration control. In Figure 4a and e the details of IP-Visio microlenses can be observed. The surface appears smoother compared to the IP-S based microlenses from Figure 4c and g. The voxel lines in IP-S are more pronounced than in IP-Visio, which is also due to the higher resolution of the IP-S resin. Figures 4b, d, f and h show the confocal metrology measurement of each microlens, and the parameter report of the differently printed structures is shown in Table 2. The use of these two acrylate-based resins further enabled quantitative comparison of the printed microlenses, providing additional characterization possibilities compared to the hydrogel samples printed in the upwards oil-immersion mode. The surface roughness parameters R_a_ and R_q_ show a relative deviation of 6% and 9 % for IP-S and a deviation of less than 0.1 % for IP-Visio. Nonetheless, they do not provide enough information when compared to the SEM observations. The profile peak height and valley depth R_p_ and R_v_ show higher peaks and deeper valleys for IP-S. This could point to the observable voxel lines, which are more prominent in the IP-S microlenses. Skew R_sk_ and Kurtosis R_ku_ also show larger differences of 33 % and 10 % respectively for IP-S while IP-Visio also presents a difference of less than 0.1 %. However, material ratio parameters R_mr_ and R_dc_ show that IP-Visio microlenses have a lower R_dc_ material ratio height differences, which more accurately matches the SEM observations. With these results, we observed that the fluorescence-immersion mode resulted in smoother surfaces when compared to the oil-immersion mode. In Supporting Information S10 to S17, the full report for each of the selected microlenses is listed as a comparison point for all parameters shown here. The full set of SEM micrographs and confocal metrology scans can be found in S18.

**Table 2.** Summary of confocal metrology report for microlenses fabricated in downward oil- and fluorescence-immersion mode.

| **System** | **QX** |  | **PPGT** |  |
| Parameter | IP-S | IP-Visio | IP-S | IP-Visio |
|---|---|---|---|---|
| R<sub>a</sub> | 0.3165 | 0.3328 | 0.3165 | 0.3447 |
| R<sub>q</sub> | 0.502 | 0.5203 | 0.4934 | 0.5403 |
| R<sub>p</sub> | 0.3029 | 0.2539 | 0.3182 | 0.2606 |
| R<sub>v</sub> | 1.549 | 1.459 | 1.398 | 1.507 |
| R<sub>z</sub> | 1.852 | 1.713 | 1.716 | 1.768 |
| R<sub>t</sub> | 3.466 | 3.338 | 3.168 | 3.469 |
| R<sub>sk</sub> | -0.840 | -0.838 | -0.699 | -0.850 |
| R<sub>ku</sub> | 5.205 | 4.846 | 4.939 | 4.89 |
| R<sub>mr</sub> | 92.23 | 91.69 | 91.69 | 91.69 |
| R<sub>dc</sub> | 0.1458 | 0.1077 | 0.21 | 0.08597 |

**Figure 4.**
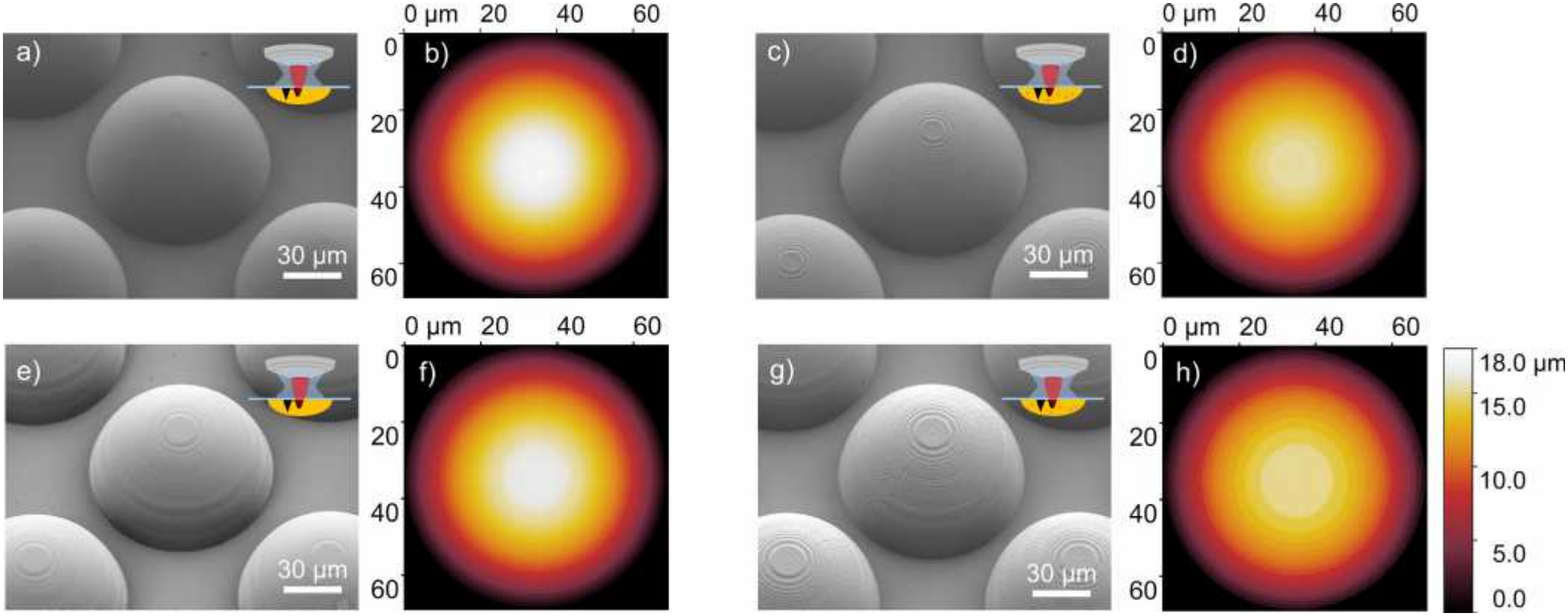
Comparison of microlenses in downward oil-immersion mode printing and downward fluorescence-immersion mode. Micrographs are bundled by resin (IP-Visio and IP-S) and method (downward oil-immersion mode and downward fluorescence-immersion mode). (a), (c), (e), and (g) show SEM micrographs. b), d), f) and h) show confocal metrology scans. (a) and (b) are based on IP-Visio in the downward fluorescence-immersion mode. (c) and (d) are based on IP-S in the downward fluorescence-immersion mode. (e) and (f) are based on IP-Visio in downward oil-immersion mode. (g) and (h) are based on IP-S in downward oil-immersion mode. The false color mapping represents the height in the confocal metrology measurement.

Figure 5 shows the characterization of fabricated pillars using downward oil- and fluorescence-immersion mode compared to the standard oil-immersion mode on PPGT systems. SEM micrographs are shown in Figure 5a and c. For the pillar arrays used here, the AR, i.e. the relation between the pillar diameter *D* and the pillar height *h*, ranges from 1:1 to 1:9.33. Generally, it was observed that low AR pillars reach a peak height around 140 µm and the tip only distorts past this height. On the contrary, high AR structures deform as well but reach larger structure heights.

**Figure 5.**
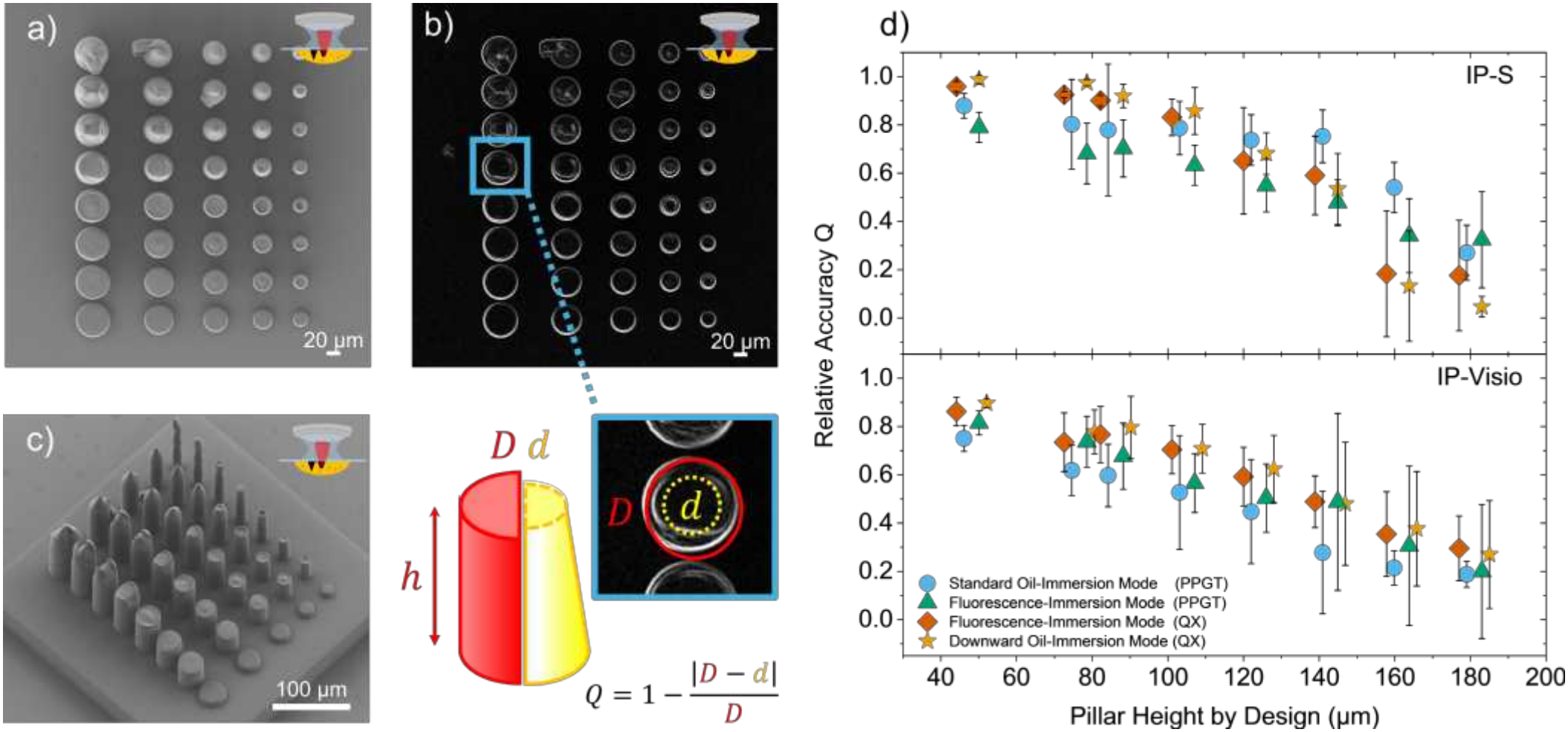
Comparison of pillar shape accuracy between oil- and fluorescence-immersion mode across PPGT and QX platforms. (a) shows the SEM micrograph of IP-S pillars fabricated with the downward fluorescence-immersion mode on QX. (b) shows the image conversion to calculate the fabricated pillar top diameter *d*. The magnified view and callout show a schematic of the designed diameter *D* and fabricated diameter *d* pillar and the relation to the pillar height *h*. The ratio referred to here is relative accuracy *Q*. (c) shows an isometric view of the pillars to detect anomalies in the evaluation of the pillar top diameter. (d) shows the relative accuracy *Q* with respect to the designed pillar height *h* and the real measured value for pillars printed with IP-S (top) and IP-Visio (bottom).

Figure 5d shows the evaluation of the relative accuracy *Q* obtained via image processing. The sample is based on all measured structures including the AR spread mentioned before. A difference of the mean in relative deviation of 3 % between oil-and fluorescence-immersion mode for the control structures from the PPGT and 6% for the QX method is observed. The *Q* accuracy decreases with height, as power is lost as the laser propagates through polymerized material. Due to the higher available power for QX systems, the laser power can be better tuned to achieve lower relative deviation. For higher structures, an increase of the relative deviation for both the QX and PPGT structures with comparable statistical deviation is observed. For the control structures, it is possible to compensate the power loss by changing the laser power with respect to the current printing distance *z* to the substrate. The relative accuracy across printing configurations and devices is comparable and therefore the methods can be used interchangeably, which is a good indication that working print jobs from standard PPGT processes can be transferred to current generation 2PP DLW equipment. The micrographs for all the combinations of methods and materials are shown in Supporting Information Figure S19. Additional evaluation for laser power variations is also depicted in Supporting Information Figure S20 for IP-S and Figure S21 for IP-Visio.

## 4 Conclusions & Outlook

This work extends the compatibility of upright 2PP-DLW systems like the Quantum X for custom, novel or non-fluorescent materials by introducing two complementary lens protective printing modes, thereby broadening the range of achievable applications in advanced microfabrication. The presented upward oil-immersion and downward oil/fluorescence-immersion modes do not only protect the lens, they also extend the compatibility to previously incompatible materials with the QX system by introducing two complementary printing approaches.

The conducted characterization and analysis of the upward oil-immersion mode via the printing of a custom material showed comparable results to the established wrapped writing mode. It was shown, that samples from PEGDA show an improved fabrication of overhanging bridges as well as accurate wall dimensions, while producing microlenses with good structural integrity.

The proposed downward oil-immersion mode and the downward fluorescence-immersion mode on the other hand, yield fabrication differences of 6% for a variety of parameters, including surface roughness and relative printing accuracy, when comparing both PPGT and Quantum X system printed samples to control samples. The difference in the results could be mostly attributable to objective lens anomalies like usage ranging from two to over ten years of usage for printing, which could be addressed through cross-fabrication with objective lenses in diverse setups. Nonetheless, for matching hatching and slicing recipes, the resulting microstructures are comparable and only the detail of the voxel shape plays a substantial role in the nanostructure of the printed structures, which can be optimized per fabrication system.

Compared to the DiLL-mode conventionally used in QX system, both methods show limitations in the achievable print height due to the restriction through the objective lens working distance, as it is commonly known for oil-immersion-based print configurations. The upward mode further benefits from not printing through already polymerized material, and could enable increased fabrication heights by printing in a multi-step process with increasing PDMS spacer thickness at each step. By printing from the bottom slide upwards, the top slide can be easily accessed which allows for a fast exchange of the resin while maintaining the immersion oil on the lens. This leads to a less cumbersome process for printing different materials, compared to remounting a foil or other protective polymer layer in between different printing steps. Both methods provide alternative approaches for printing fragile features, multi-material structures, and *in-situ* applications, avoiding potential displacement or deformation caused by direct objective lens immersion and positioning stage movements.

The demonstrated upwards oil-immersion mode is expected to be particularly suited for material screening and particle-loaded resins, with potential applications in cell-based printing. The downward fluorescence-immersion mode facilitates reliable interface detection and controlled polymerization in non-fluorescent materials while protecting the objective lens, and may enable future printing of solid positive-tone resists. This work may also be expanded to other current-generation upright printing systems, as well as home-built setups with custom interface finding algorithms, thereby broaden the investigation possibilities of novel materials in current generation devices.

## ACKNOWLEDGMENTS

The authors thank Sophia Schmidt for the her support with the preparation of silanized slides. The authors thank Sadaf Pashapour and the Microfabrication and Microfluidic Core Facility (µFluCF) at the Institute of Molecular Systems Engineering and Advanced Materials (IMSEAM) of Heidelberg University, partly funded by the Health + Life Science Alliance Heidelberg Mannheim, for providing the PDMS sheets. The Health + Life Science Alliance provided state funds approved by the State Parliament of Baden-Württemberg. We further acknowledge support by the Nanostructure Service Laboratory (NSL) at the Karlsruhe Institute of Technology (KIT) for the facility accommodation that allowed for complementary 3D-fabrication of structures, SEM imaging and confocal metrology. The authors acknowledge funding by the Deutsche Forschungsgemeinschaft (DFG, German Research Foundation) under Germany’s Excellence Strategy - 2082/1-390761711 and 2082/2-390761711 (3D Matter Made to Order), and the Karlsruhe School of Optics & Photonics (KSOP). M.S., Z.T. and G.D. are also thankful for the Carl-Zeiss-Stiftung for financial support via the Carl-Zeiss-Stiftung Focus@HEiKA. O.T.P. thanks financial support by the DFG project FOR2824 (Project number 398143140). Z.T. thanks the Deutsche Forschungsgemeinschaft (DFG) for funding through SFB 1129 (Projektnummer 240245660). G.D. thanks financial support by the research initiative CRC 1550, Project A12.

S.B. acknowledges funding through the Carl-Zeiss-Stiftung (CZS Nexus Grant P2023-09-007). We further acknowledge support from the Deutsche Forschungsgemeinschaft (DFG) and Open Access Publishing Fund of Karlsruhe Institute of Technology. The authors acknowledge funding that enabled the acquisition of the Nanoscribe Photonic Professional GT2 (INST 35/1643-1 FUGG).

## Authors Contributions

O.T.P. and M.S. contributed equally to this work. O.T.P. - Data curation, Formal analysis, Investigation, Methodology (downward fluorescent printing mode, adaptive DeScribe approach), Validation, Visualization, Writing – original draft (lead); M.S. - Data curation, Formal analysis, Investigation, Methodology (upward printing mode), Validation, Visualization, Writing – original draft (lead); Z.T. - Data curation, Formal analysis, Investigation, Methodology (downward oil printing mode, native DeScribeX approach), Validation, Visualization, Writing – original draft (supporting); G.D. - Data curation, Formal analysis, Investigation, Validation, Visualization, Writing – original draft (supporting); J.A-H. - Writing – review & editing, Funding acquisition, Resources; C.S-U. - Writing – review & editing, Funding acquisition, Resources; U.L. - Writing – review & editing, Funding acquisition, Resources; N.W.R. - Writing – review & editing; S.B. - Writing – review & editing, Validation, Project administration, Funding acquisition, Supervision, Resources.

## Conflict of Interest

M.S. is currently employed by Nanoscribe GmbH & Co. KG. The research presented in this manuscript was conducted prior to her employment at Nanoscribe GmbH & Co. KG. The other authors declare no conflict of interest.

## Data Availability Statement

The data that support the findings of this study are available from the corresponding author upon reasonable request.

## Supporting Information

Additional supporting information can be found online in the Supporting Information section.

## Notes

### Competing Interest Statement

The authors have declared no competing interest.

