## Supplementary Material for "Expanding Resin Compatibility for Upright Two-Photon Lithography Systems via Lens-Protective Printing Modes"

---

#### CONTENTS

- S1. Visual Step-by-Step Workflow Documentation
- S2. Dimensions of 3D Models
- S3. Confocal Metrology Reports: Upward Oil-Immersion Mode and Wrapped Writing Mode
- S4. SEM Imaging of PEGDA Samples: Upward Oil-Immersion Mode and Wrapped Writing Mode
- S5. Confocal Metrology Reports: Downward Fluorescence-Immersion Mode and Experimental Controls
- S6. Comparison of Microlenses in Standard Oil-Immersion Mode and Fluorescence-Immersion Mode for PPGT Printing and Downward Oil-/Fluorescence-Immersion Mode in QX
- S7. Comparison of Pillar Arrays in Standard Oil-Immersion Mode and Fluorescence-Immersion Mode for PPGT Printing and Downward Oil-/Fluorescence-Immersion Mode in QX
- S8. Demonstration of Other 3D Models or Resins
- S9. Silanization Procedure
- S10. ORCID-iDs of Authors

### Visual Step-by-Step Workflow Documentation

#### Upward Oil-Immersion Mode on Quantum X

This section provides a detailed step-by-step overview of the upward oil-immersion mode for users of a Quantum X (Nanoscribe, Germany) using the 25X objective. The resin shown here is exemplary and is based on the experiments of this work. The material, substrate type and substrate holder can be changed according to the respective printing goal and application.

1. Confirm that the machine is in a normal and ready state.
2. Mount the 25X objective in its holder, rotate the adjustment ring (correction collar) to “oil” and insert the objective holder into the Quantum X objective lens slot (Figure S1a).
3. Prepare the substrate by fixing it to a substrate holder of choice with e.g. green tape or a locking slider. When using the two inch sample holder, ensure that the substrate is fixed in accordance with the alignment features of the sample holder. Confirm that the substrate is not shifting its position. This allows safe operation of the device without damaging the objective (Figure S1b).
4. Place a clean PDMS spacer on the slide, as described in the main manuscript. In this example, a 100 μm thick spacer with a rectangular cutout was used (Figure S1c). Adequate sealing can be observed by a visual attachment of the spacer to the substrate leaving no entrapped air pockets. The maximum height of the spacer is limited to the working distance of the objective lens used, subtracted by the height of the top glass slide.
5. Add the resin in the calculated amount required to fill the reservoir without introducing entrapped bubbles. (Figure S1d).
6. Seal the resin inside the spacer with a 100 μm thick glass slide (#0 slide), with a larger area than the spacer (Figure S1e). The glass slide should be placed on the PDMS spacer sufficiently to prevent movement, which must be verified during assembly.
7. Ensure that no resin leaks to the top of the slide. This is crucial because the slide will later face the objective. Apply one drop of immersion oil to the top slide facing the objective lens (Figure S1f).
8. Insert the substrate holder into the Quantum X sample holder slot (Figure S1g).
9. Load the sample holder with "Load substrate" button on screen and position the objective above the oil droplet using the camera views. Use the manual stage control to slowly lower the objective lens towards the oil droplet while monitoring with the camera view L until the oil droplet makes contact with the objective lens and forms the meniscus. (Figure S1h).
10. Find the interface manually or by automatic interface finding:

    - Manual interface finding should be used for non-fluorescent resin: Enable the laser beam emission with sufficient laser power. We recommend laser power between 10 mW and 20 mW depending on the sensitivity of the resin. Lower the objective manually 10 μm steps until the resin curing is observable. This can be seen from a change of contrast where the laser is focused. Using the virtual view, move towards the lower substrate until the curing point is no longer observable. (Figure S1i).
    - Automatic interface finding can be used for fluorescent resin: For this, the focus of the objective lens must be within the resin. Interface can then be found automatically in Quantum X systems as described in Nanoguide (Figure S1j). Abort movement immediately if the objective lens approaches the top glass slide too closely, to prevent collision.

11. Prepare your job file using the upwards print direction similar to the standard DiLL-mode recipes with DescribeX (Figure S1k). Export the project and upload it to the Quantum X server. Interface finding must be deactivated manually in the gwl-code if the resin is non-fluorescent.
12. After printing, move away manually from the substrate in steps of 100 μm to ensure that the objective lens retraction is slow and does not damage the printed structures or the objective lens. Finally, press the "unload substrate" in the touch screen.
13. Carefully detach the top slide using tweezers. Afterwards, clean the tweezers to remove any residual immersion oil.

Disclaimer: This printing strategy deviates from the safe working mode within the warranty and reliability of Quantum X systems. Users have full responsibility of operating the Quantum X system without damaging its constitutive parts, including the stage, sample holders and objective lens. This approach partially works with IP-Visio (Nanoscribe) and other non-/low-fluorescent resins. For these resins, please also refer to the downward oil/fluorescence-immersion mode presented in this paper.

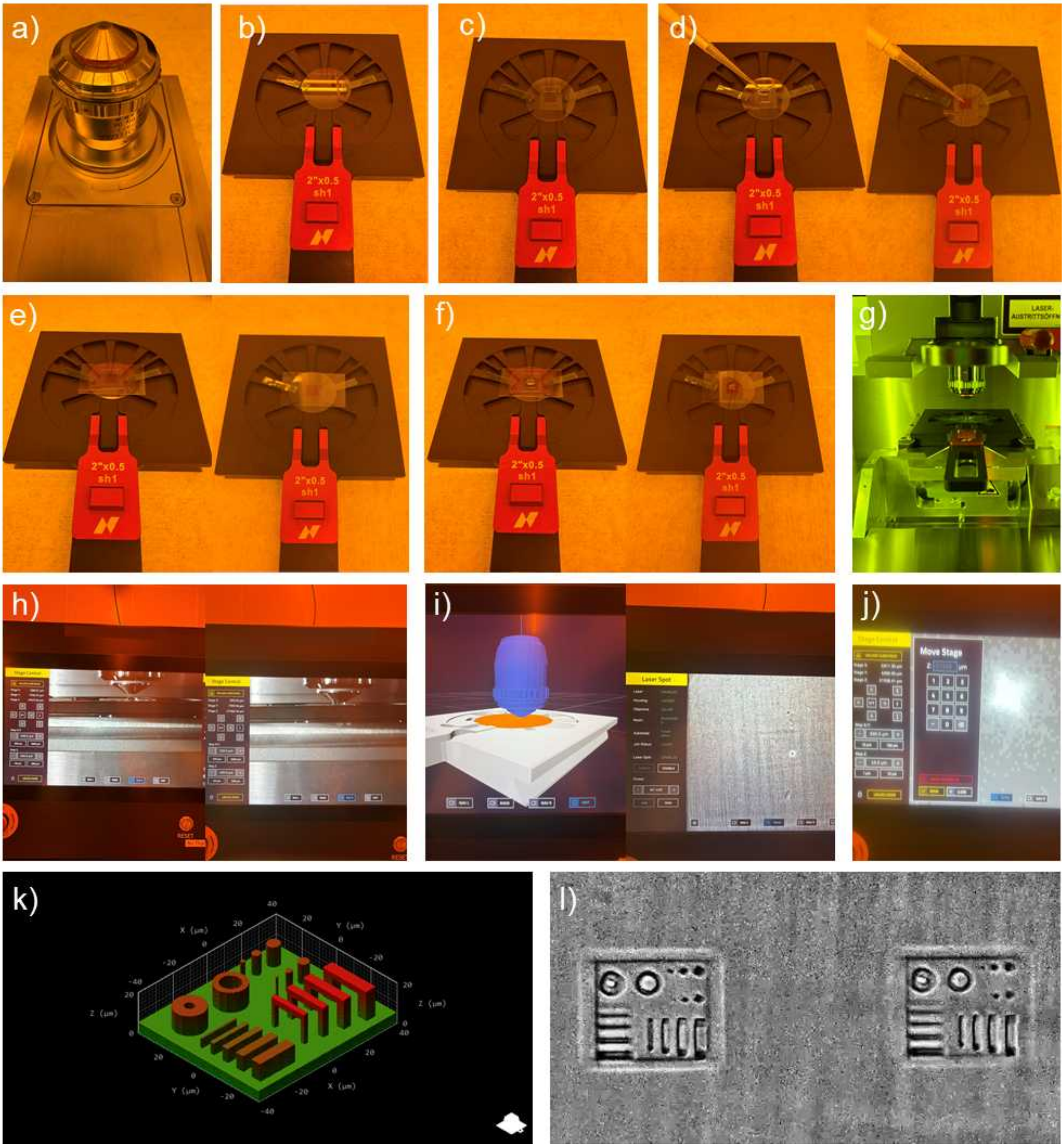

**FIGURE S1** | Images of the step-by-step workflow of the upward oil-immersion mode on Quantum X. (a) Mounted 25x objective lens showing the adjustment ring position set to "oil" immersion. (b) Silanized substrate fixed to the two inch substrate sample holder. (c) PDMS spacer with reservoir mounted on the glass slide slide. (d) PDMS spacer with reservoir filled with a PEGDA resin (left: PEGDA resin, right: Rhodamine-incorporated PEGDA resin). (e) Glass slide sealing the reservoir. (f) Droplet of immersion oil applied on the top slide. (g) Objective lens holder and sample holder mounted to the Quantum X device. (h) Positioning of objective lens above the oil droplet and manual approach to the oil droplet.(i) Virtual view for control of objective lens position and main camera view with the laser turned on in for manual interface finding. (j) Automatic interface finding for the case of fluorescence (here rhodamine presence) in PEGDA formulation. (k) 3D representation of selected multi-feature test file. (l) Example of PEGDA-based printed structure without rhodamine in main camera view of Quantum X.

### Downward Fluorescence-Immersion Mode on Quantum X - Software Side

This section provides a step-by-step overview of the downward fluorescent-immersion mode on the software side for users of a Quantum X (Nanoscribe GmbH, Germany) using the 25X objective. Two options to generate valid NANODS files are presented.

**Adapted DeScribe-based Export Process:** Provides GWL-based file generation based on a modified file from DeScribe (PPGT) software. Only linear (e.g. fixed steps) slicing is possible. By this, the file size is larger, but layer-by-layer programming is possible.

1. Use DeScribe 2.7 to import STL files. Set "Use NanoWrite 1.7 Compatibility Mode" in the Text Editor options before starting.
2. Use a printing recipe of choice corresponding to the print properties: Slicing and hatching can be chosen independently. It is preferable to use constant slicing distance instead of adaptive as the z position will be the same for all $z$-drive positions. Otherwise, a function to set the non-linear position for adaptive slicing must be implemented.
3. Choose an exporting method corresponding to the most convenient file to modify afterwards:
   (a) Before exporting the data, set “**Microscope Z-drive**” to make a simple replace operation in the **gwl** file afterwards.
   (b) Results are essentially the same with either method. File size is not particularly improved for either option as all coordinates are explicitly written.
4. With NanoWrite 1.7 mode enabled, export the STL to generate the well-known `job.gwl`, `data.gwl` and `0_0_0.gwl` files (which includes the raw raster data generated by DeScribe 2.7).
5. Comment out PPGT-specific commands ("`ContinuousMode`", "`PiezoSettlingTime`","`InvertZAxis`" and "`GalvoAcceleration`").
6. Add an appropriate z-axis offset. The general formula is $z = -(z_s + z_0)$ where $z_s$ is the substrate thickness (typically $170 \pm 5$ µm) and $z_0$ is the design height of the structure.
7. Add a variable "`$z_step = x.x`" anywhere before including the data.
8. The **job** file should look like Figure S2a). No changes are needed to the **data** file as shown in Figure S2b).
9. Open the **gwl** file and replace “`AddZDrivePosition x.x`” where `x.x` is the slicing step chosen for -x.x. It is also possible to change for a variable e.g. “`AddZDrivePosition $z_step`” which can then be assigned in the job.gwl file. This is shown in S2c) for a single step.
10. Choose “`Galvo`” for the z-axis if it is more convenient to find each raster coordinate and change the z-value to its negative.
11. Corroborate that the design is correctly located between -170 µm and -360 µm by observing an inverted print in the simulation window as shown in Figure S2d).

**Native DeScribeX Export Process:** Provides native GWLB file generation to directly print using Quantum X software. Adaptive slicing is possible, but direct layer-by-layer laser power modification is excluded, because the binary files are directly generated with this process and they can no longer be modified by the user.

1. Use the latest version of DeScribeX available. During the writing process of this manuscript, DeScribe version 5.0 was used for exporting all job files.
2. After opening the desired STL file, rotate the structure along the $y$-axis by 180°. This will leave the structure in the correct position in the $z$-direction, pointing downwards in the laboratory reference.
3. Use a printing recipe of choice corresponding to the print properties: Slicing and hatching can be chosen independently.
4. Choose an exporting method corresponding to the most convenient file to modify afterwards:
   (a) Before exporting the data, set “**Z-direction**” to point **Downwards (-z)**. This will start the hatching in the correct position (starting from the substrate).
   (b) Results are essentially the same with either method. File size is not particularly improved for either option as all coordinates are explicitly written.
5. Add an appropriate z-axis offset. The general formula is $z = -(z_s + z_0)$ where $z_s$ is the substrate thickness (typically $170 \pm 5$ µm) and $z_0$ is the design height of the structure.
6. Corroborate that the design is correctly located between -170 µm and -360 µm by observing an inverted print in the simulation window as shown in Figure S2d).

#### Downward Fluorescence-Immersion Mode on Quantum X - Hardware Side

To print samples in downward fluorescence-immersion mode, the same conditions as for printing in GT oil mode are necessary:

1. Select an objective for the printing task. Only 25x objective lens (Medium-feature printing set) has been tested for this configuration.
   Figure S2e) shows the 25x objective lens mounted. The position of the objective lens adjustment ring follows the position suggested by the manufacturer (set to "GLY" line).
2. A glass substrate with thickness <360 μm is mounted to print on the opposite side of the objective immersion mode. The suggested substrates are #1.5 coverslips with thickness of $170 \pm 5$ μm.
3. A silanization procedure is strongly suggested to promote good adhesion to the substrate.
4. The immersion medium is suggested to be IP-S, as before the writing of this manuscript with DeScribeX Version 4.22 it was not possible to select the interface finding mode through DeScribeX. From version 5.0, the interface finding mode can be selected through DeScribeX.
5. The use of a small adapter for 30 mm diameter coverslips for the two inch (2") sample holder is recommended here (as shown in Figure S2f) and g). A space between the sample holder bottom and the resin is recommended to avoid contamination of the holder. This can be achieved by placing a small 16×16 substrate at the bottom of the sample holder so the dripping resin does not flow into the metal plate.
6. Spreading the desired photoresist to print after drop-casting is recommended to avoid drooping to the sample holder.
7. When using a sample holder adapter, we recommend using the total height of the sample holder adapter and sampleholder as a sample input to avoid crashing the objective. We use a 3 mm sampleholder adapter, with a 0.5 mm recess. Thus the height to the bottom of the sampleholder adapter is 2.5 mm. In NanoSQX, the sample height was hence set to 2400 μm, as shown in Figure S2i) and j). The height of the sample must be calculated so that the system is able to reach the highest position without touching the soft limit imposed by NanoSQX. This can be achieved by optimizing the position on the immersion IP-S side, by changing the value of the substrate thickness until the $z$-direction up-button is grayed out. After this, adding between 360 μm and 380 μm as shown in Figure S2k).
8. After approaching, the printing process is followed as usual (as shown in Figure S2l).

Disclaimer: This printing strategy deviates from the safe working mode within the warranty and reliability of Quantum X systems. Users have full responsibility of operating the Quantum X system without damaging its constitutive parts, including the stage, sample holders and objective lens.

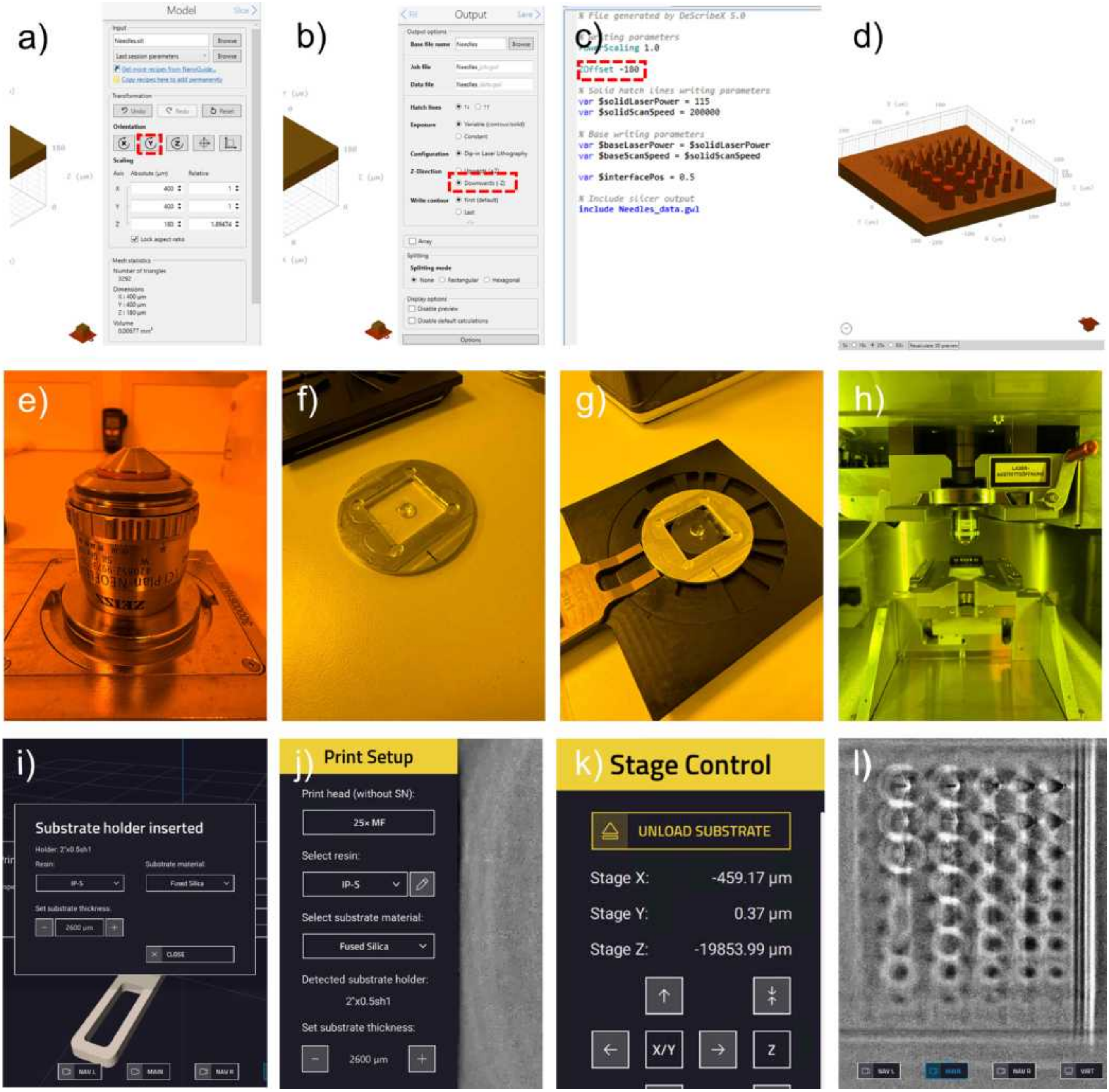

**FIGURE S2** | Images of the step-by-step workflow of the downward fluorescence-immersion mode on Quantum X. (a) Model modification of source STL by rotating the $y$-axis by $180°$. (b) Output modification of exported GWL by changing the direction to "Downwards (-Z)". (c) Adding "ZOffset" to job file. (d) Simulation of structure after code adaptation. (e) Mounted objective of choice. (f) Sample adapter with glass sample mounted . (g) Sample adapter fixed to a 2" holder. (h) Objective mounted on QX system. (i) Settings for sample adapter, sample holder and sample (substrate thickness will be higher). (j) Substrate thickness for 3 mm adapter. (k) Stage control view when the sample height is optimized. (l) Structure is printed after loading the job.

### Dimensions of 3D Models

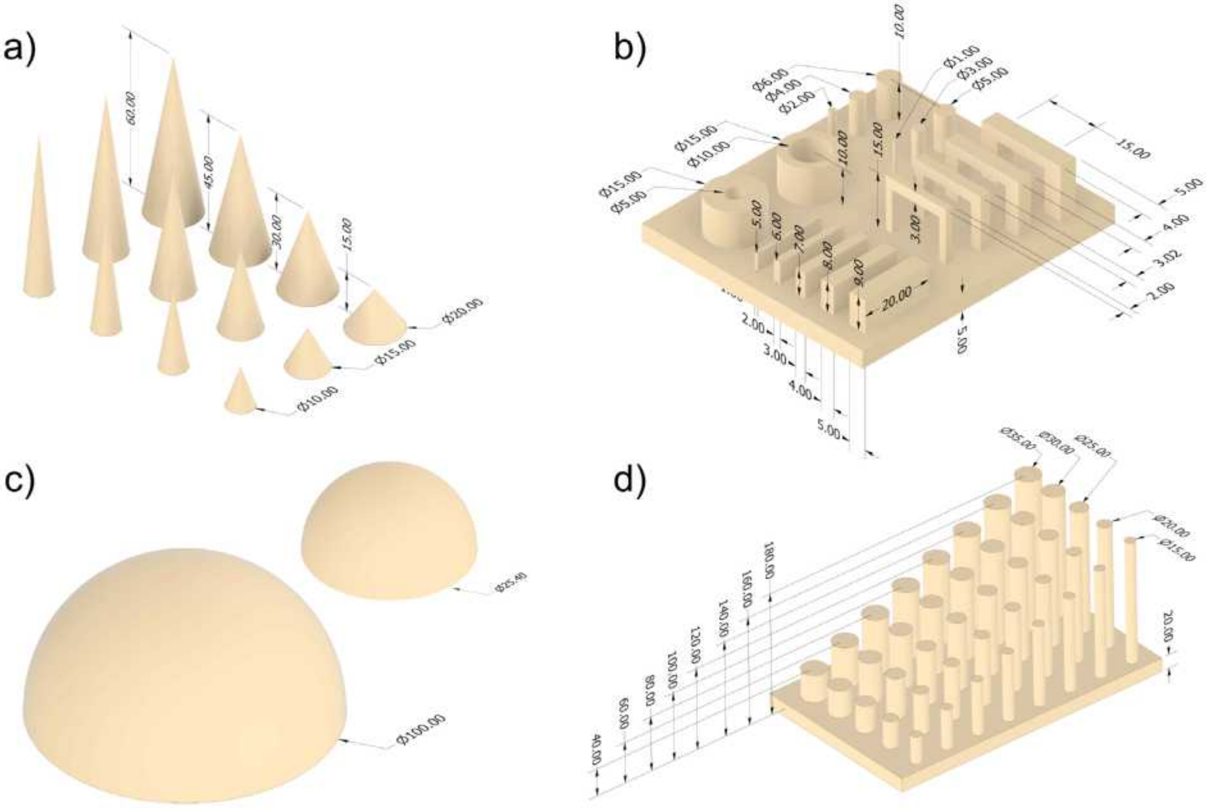

**FIGURE S3** | Dimensions in μm of the 3D printed models used for the evaluation the printing modes throughout this work. (a) Needle array and (b) multi-feature test structure that were printed with PEGDA for evaluating the upward oil-immersion mode. (c) Microlenses printed with IP-Visio and IP-S for evaluating the downward modes (100 μm) and PEGDA for the upward mode (25.4 μm). (d) Pillars printed with IP-Visio and IP-S for the assessment of downward modes.

### Confocal Metrology Reports: Upward Oil-Immersion Mode and Wrapped Writing Mode

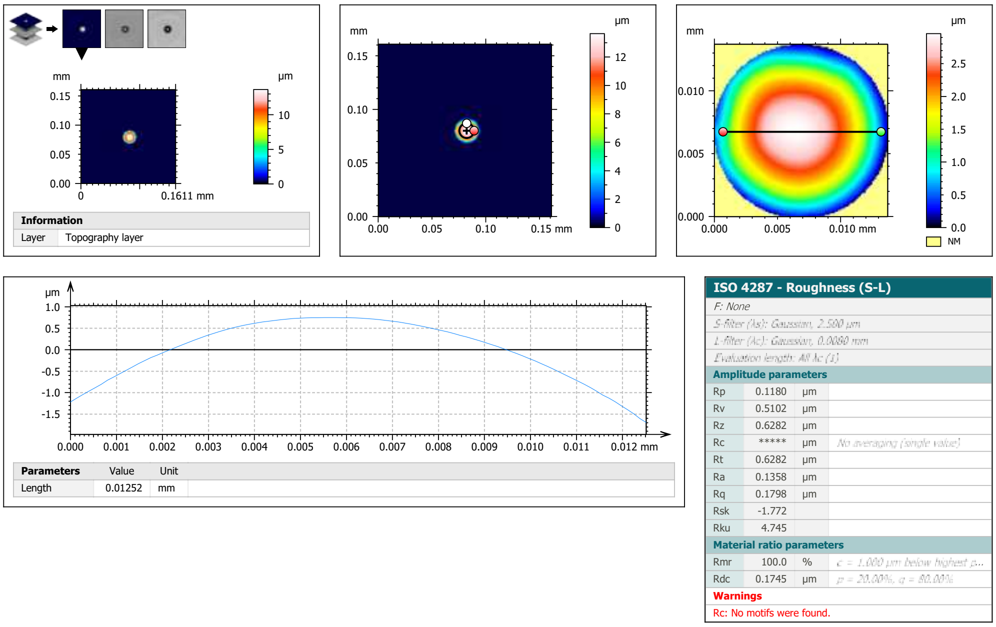

| **Information** | |
| --- | --- |
| Layer | Topography layer |

| **Parameters** | Value | Unit |
| --- | --- | --- |
| Length | 0.01252 | mm |

| **ISO 4287 - Roughness (S-L)** | | | |
| --- | --- | --- | --- |
| *F: None* | | | |
| *S-filter (λs): Gaussian, 2.500 µm* | | | |
| *L-filter (λc): Gaussian, 0.0080 mm* | | | |
| *Evaluation length: All λc (1)* | | | |
| **Amplitude parameters** | | | |
| Rp | 0.1180 | µm | |
| Rv | 0.5102 | µm | |
| Rz | 0.6282 | µm | |
| Rc | ***** | µm | *No averaging (single value)* |
| Rt | 0.6282 | µm | |
| Ra | 0.1358 | µm | |
| Rq | 0.1798 | µm | |
| Rsk | -1.772 | | |
| Rku | 4.745 | | |
| **Material ratio parameters** | | | |
| Rmr | 100.0 | % | *c = 1.000 µm below highest p...* |
| Rdc | 0.1745 | µm | *p = 20.00%, q = 80.00%* |
| **Warnings** | | | |
| Rc: No motifs were found. | | | |

MarSurf MfM Standard 8.1.9413

**FIGURE S4** | Full report of confocal metrology of upward oil-immersion mode of PEGDA microlens using 100x objective lens.

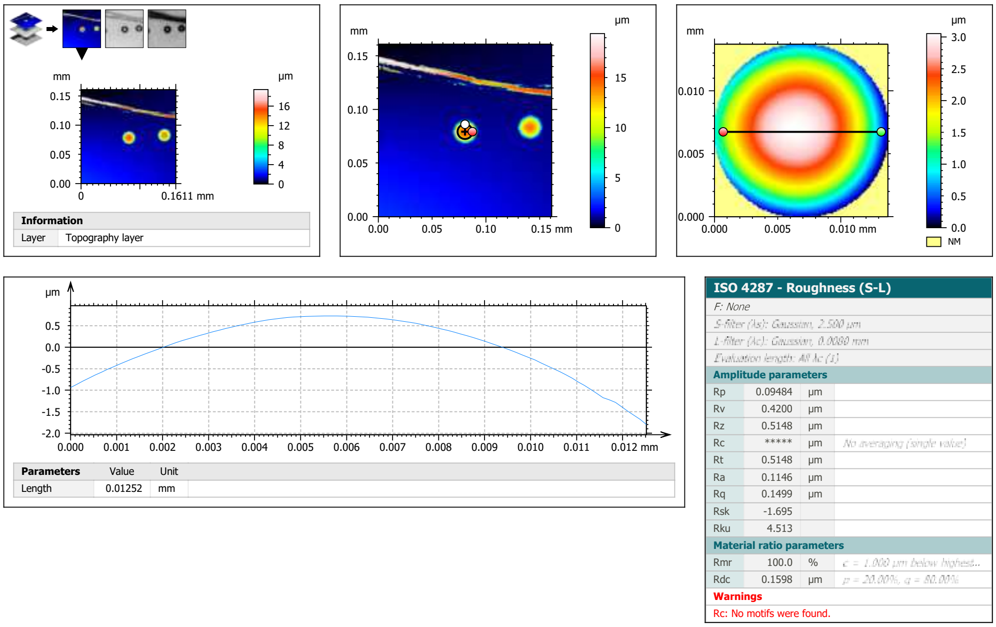

| **Information** | |
| --- | --- |
| Layer | Topography layer |

| **Parameters** | Value | Unit |
| --- | --- | --- |
| Length | 0.01252 | mm |

| **ISO 4287 - Roughness (S-L)** | | | |
| --- | --- | --- | --- |
| *F: None* | | | |
| *S-filter (λs): Gaussian, 2.500 µm* | | | |
| *L-filter (λc): Gaussian, 0.0080 mm* | | | |
| *Evaluation length: All λc (1)* | | | |
| **Amplitude parameters** | | | |
| Rp | 0.09484 | µm | |
| Rv | 0.4200 | µm | |
| Rz | 0.5148 | µm | |
| Rc | ***** | µm | *No averaging (single value)* |
| Rt | 0.5148 | µm | |
| Ra | 0.1146 | µm | |
| Rq | 0.1499 | µm | |
| Rsk | -1.695 | | |
| Rku | 4.513 | | |
| **Material ratio parameters** | | | |
| Rmr | 100.0 | % | *c = 1.000 µm below highest...* |
| Rdc | 0.1598 | µm | *p = 20.00%, q = 80.00%* |
| **Warnings** | | | |
| Rc: No motifs were found. | | | |

MarSurf MfM Standard 8.1.9413

**FIGURE S5** | Full report of confocal metrology of wrapped writing mode of PEGDA microlens using 100x objective lens.

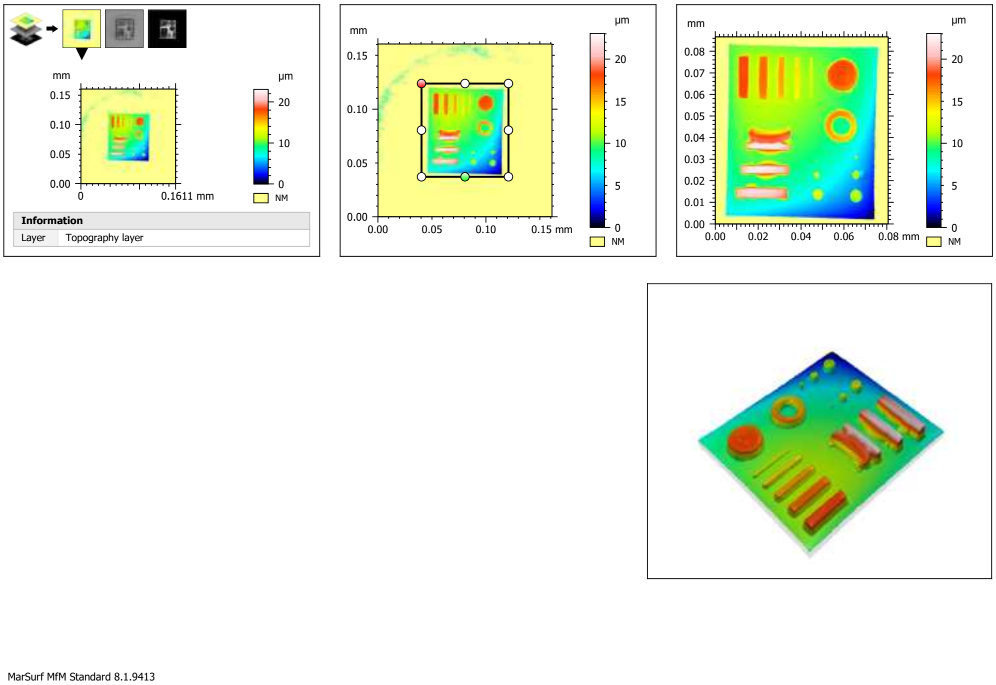

**FIGURE S6** | Full report of confocal metrology of wrapped writing mode of multi-feature structure using 50x objective lens.

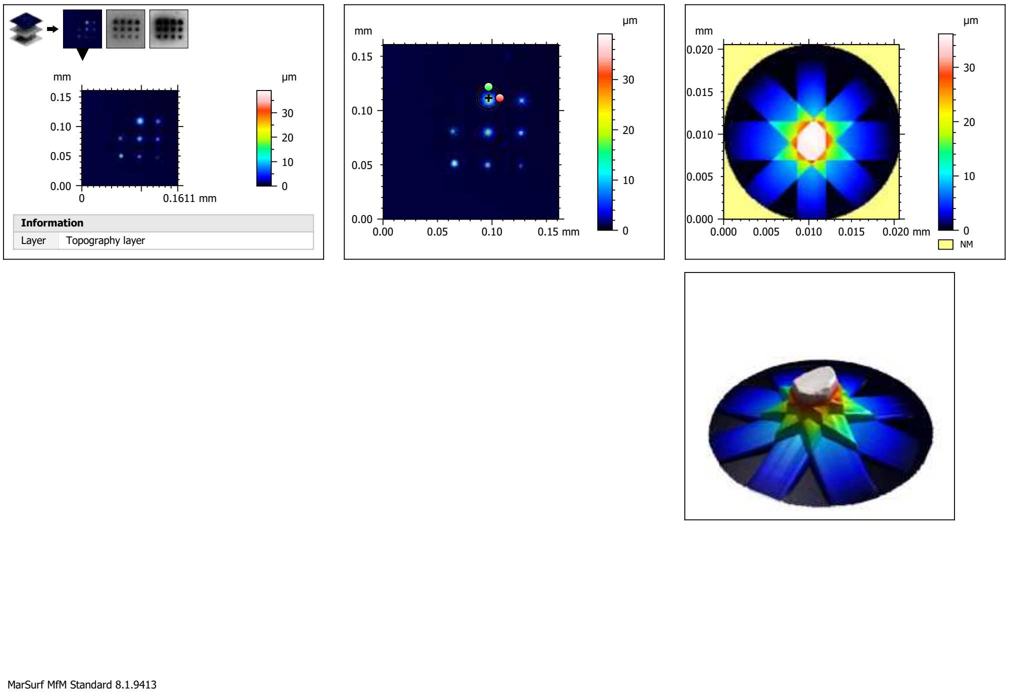

**FIGURE S7** | Full report of confocal metrology of wrapped writing mode of needle array using 50x objective lens.

### SEM Imaging of PEGDA Samples: Upward Oil-Immersion Mode and Wrapped Writing Mode

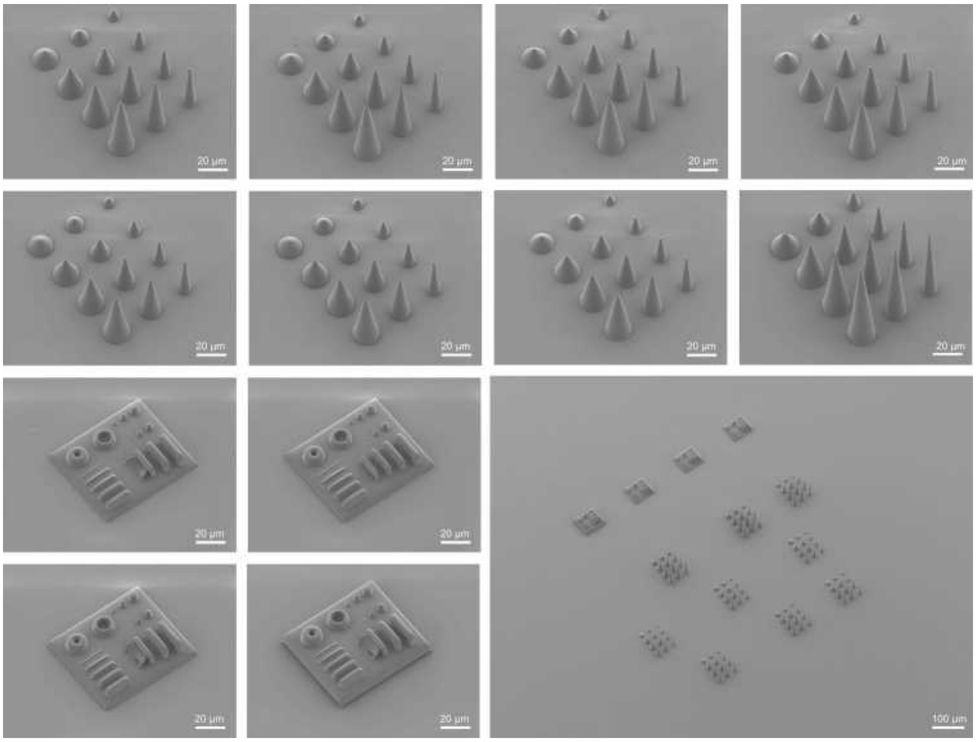

**FIGURE S8** | Structures fabricated in wrapped writing mode.

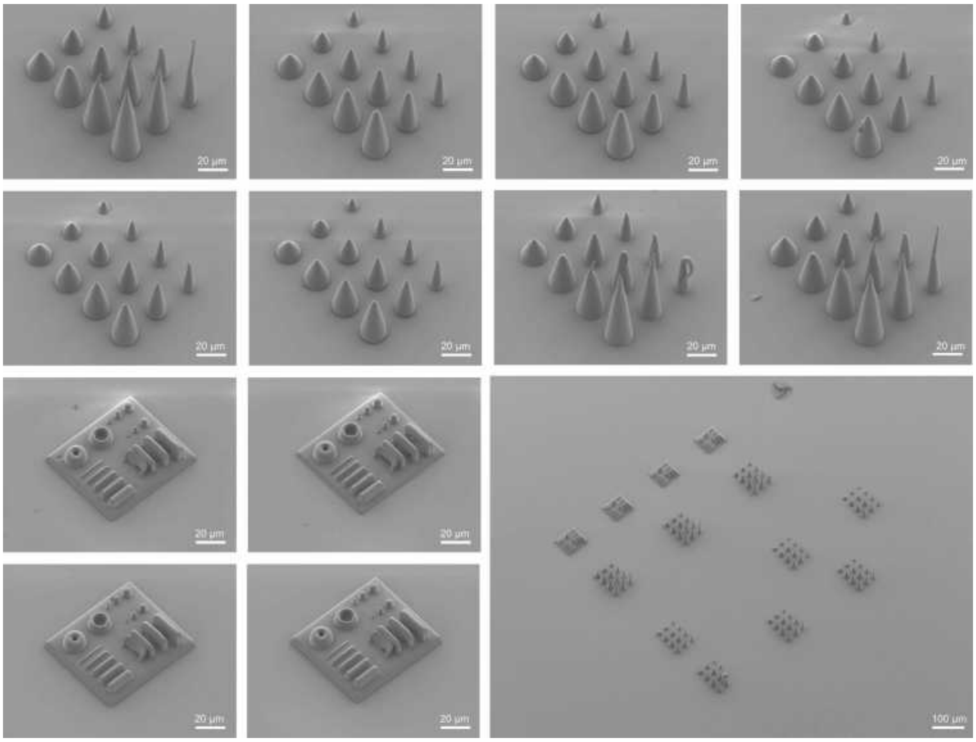

**FIGURE S9** | Structures fabricated in upward oil-immersion mode.

### Confocal Metrology Reports: Downward Fluorescence-Immersion Mode and Experimental Controls

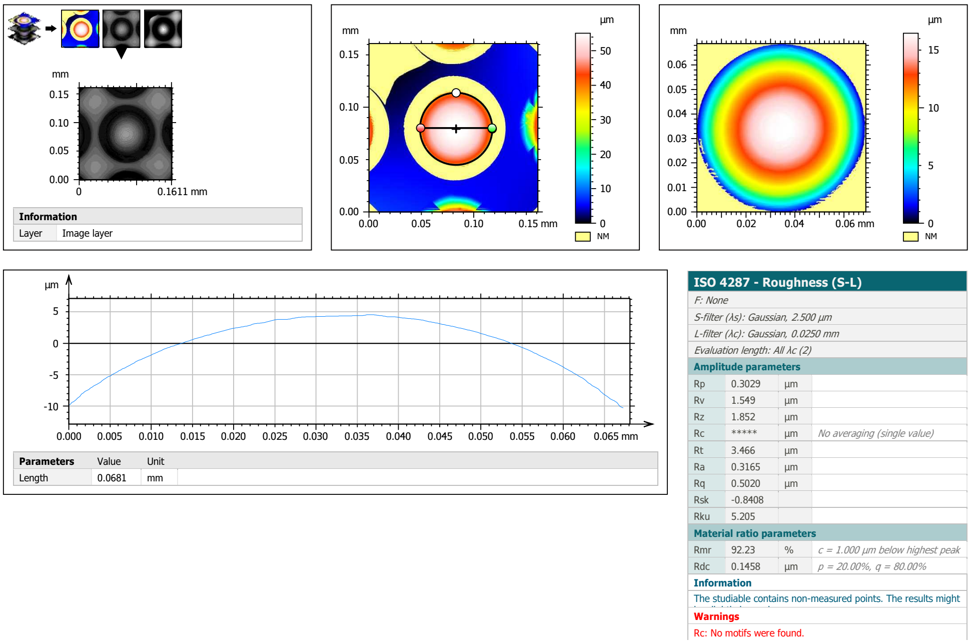

| **Information** | |
| --- | --- |
| Layer | Image layer |

| **Parameters** | Value | Unit |
| --- | --- | --- |
| Length | 0.0681 | mm |

| **ISO 4287 - Roughness (S-L)** | | | |
| --- | --- | --- | --- |
| *F: None* | | | |
| *S-filter (λs): Gaussian, 2.500 µm* | | | |
| *L-filter (λc): Gaussian, 0.0250 mm* | | | |
| *Evaluation length: All λc (2)* | | | |
| **Amplitude parameters** | | | |
| Rp | 0.3029 | µm | |
| Rv | 1.549 | µm | |
| Rz | 1.852 | µm | |
| Rc | ***** | µm | *No averaging (single value)* |
| Rt | 3.466 | µm | |
| Ra | 0.3165 | µm | |
| Rq | 0.5020 | µm | |
| Rsk | -0.8408 | | |
| Rku | 5.205 | | |
| **Material ratio parameters** | | | |
| Rmr | 92.23 | % | *c = 1.000 µm below highest peak* |
| Rdc | 0.1458 | µm | *p = 20.00%, q = 80.00%* |
| **Information** | | | |
| The studiable contains non-measured points. The results might [illegible] | | | |
| **Warnings** | | | |
| Rc: No motifs were found. | | | |

**FIGURE S10** | Full report of confocal metrology of downward fluorescence-immersion mode mode (at PPGT) of IP-S microlens using 100x objective lens.

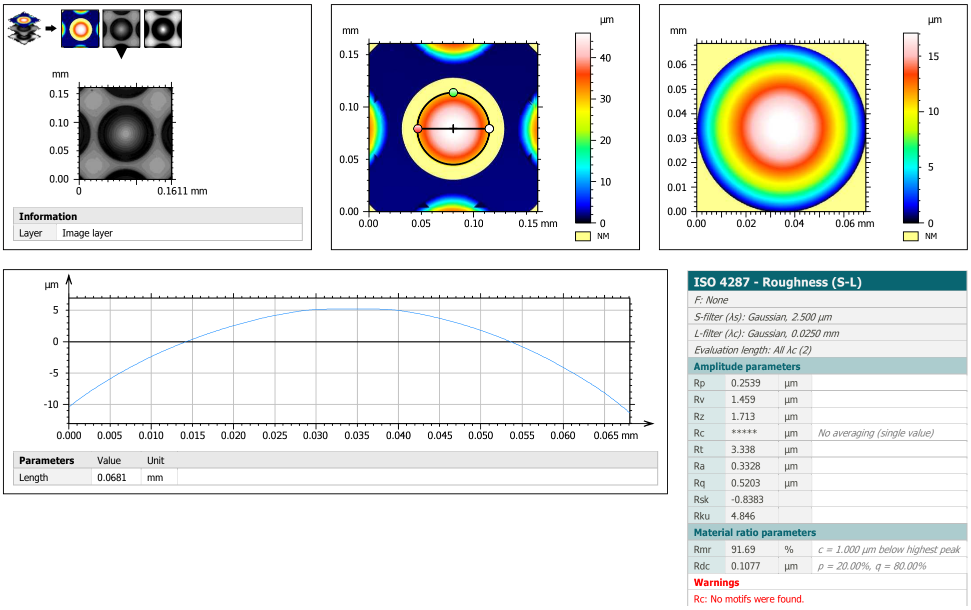

| **Information** | |
| --- | --- |
| Layer | Image layer |

| **Parameters** | Value | Unit |
| --- | --- | --- |
| Length | 0.0681 | mm |

| **ISO 4287 - Roughness (S-L)** | | | |
| --- | --- | --- | --- |
| *F: None* | | | |
| *S-filter (λs): Gaussian, 2.500 µm* | | | |
| *L-filter (λc): Gaussian, 0.0250 mm* | | | |
| *Evaluation length: All λc (2)* | | | |
| **Amplitude parameters** | | | |
| Rp | 0.2539 | µm | |
| Rv | 1.459 | µm | |
| Rz | 1.713 | µm | |
| Rc | ***** | µm | *No averaging (single value)* |
| Rt | 3.338 | µm | |
| Ra | 0.3328 | µm | |
| Rq | 0.5203 | µm | |
| Rsk | -0.8383 | | |
| Rku | 4.846 | | |
| **Material ratio parameters** | | | |
| Rmr | 91.69 | % | *c = 1.000 µm below highest peak* |
| Rdc | 0.1077 | µm | *p = 20.00%, q = 80.00%* |
| **Warnings** | | | |
| Rc: No motifs were found. | | | |

**FIGURE S11** | Full report of confocal metrology of downward fluorescence-immersion mode mode (at PPGT) of IP-Visio microlens using 100x objective lens.

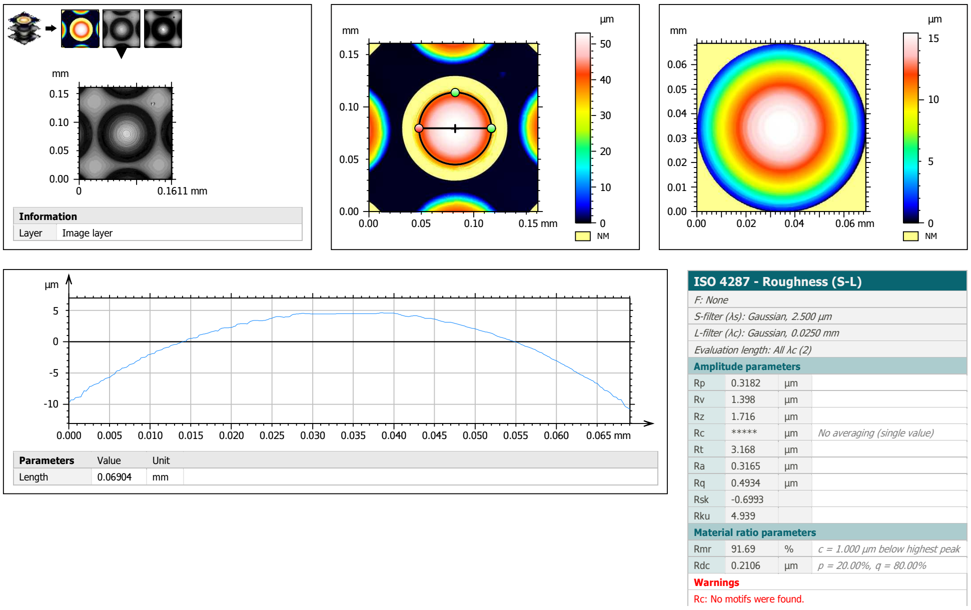

| Information | |
| --- | --- |
| Layer | Image layer |

| Parameters | Value | Unit |
| --- | --- | --- |
| Length | 0.06904 | mm |

| ISO 4287 - Roughness (S-L) | | | |
| --- | --- | --- | --- |
| *F: None* | | | |
| *S-filter (λs): Gaussian, 2.500 µm* | | | |
| *L-filter (λc): Gaussian, 0.0250 mm* | | | |
| *Evaluation length: All λc (2)* | | | |
| **Amplitude parameters** | | | |
| Rp | 0.3182 | µm | |
| Rv | 1.398 | µm | |
| Rz | 1.716 | µm | |
| Rc | ***** | µm | *No averaging (single value)* |
| Rt | 3.168 | µm | |
| Ra | 0.3165 | µm | |
| Rq | 0.4934 | µm | |
| Rsk | -0.6993 | | |
| Rku | 4.939 | | |
| **Material ratio parameters** | | | |
| Rmr | 91.69 | % | *c = 1.000 µm below highest peak* |
| Rdc | 0.2106 | µm | *p = 20.00%, q = 80.00%* |
| **Warnings** | | | |
| Rc: No motifs were found. | | | |

**FIGURE S12** | Full report of confocal metrology of downward fluorescence-immersion mode mode (at QX) of IP-S microlens using 100x objective lens.

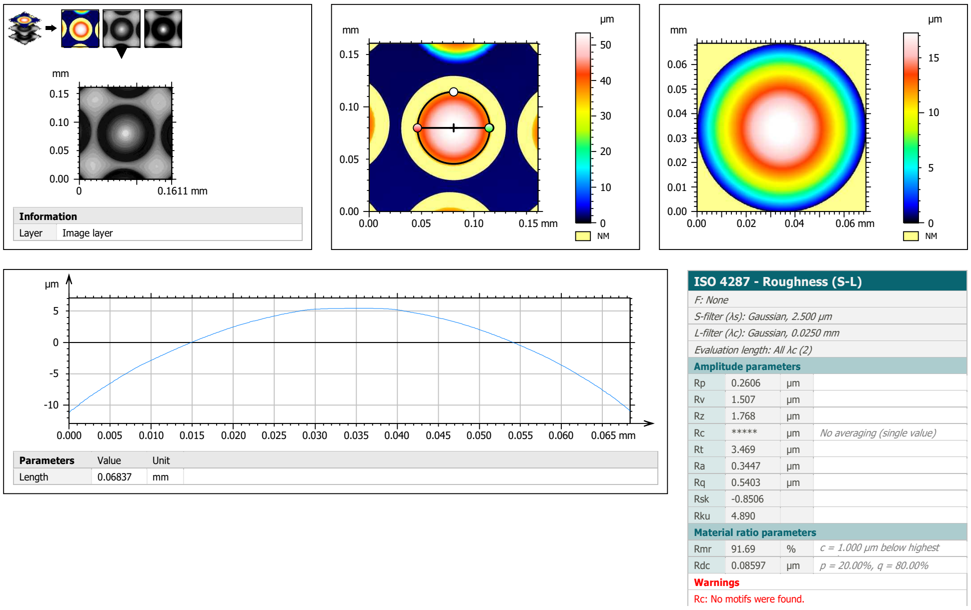

| Information | |
| --- | --- |
| Layer | Image layer |

| Parameters | Value | Unit |
| --- | --- | --- |
| Length | 0.06837 | mm |

| ISO 4287 - Roughness (S-L) | | | |
| --- | --- | --- | --- |
| *F: None* | | | |
| *S-filter (λs): Gaussian, 2.500 µm* | | | |
| *L-filter (λc): Gaussian, 0.0250 mm* | | | |
| *Evaluation length: All λc (2)* | | | |
| **Amplitude parameters** | | | |
| Rp | 0.2606 | µm | |
| Rv | 1.507 | µm | |
| Rz | 1.768 | µm | |
| Rc | ***** | µm | *No averaging (single value)* |
| Rt | 3.469 | µm | |
| Ra | 0.3447 | µm | |
| Rq | 0.5403 | µm | |
| Rsk | -0.8506 | | |
| Rku | 4.890 | | |
| **Material ratio parameters** | | | |
| Rmr | 91.69 | % | *c = 1.000 µm below highest* |
| Rdc | 0.08597 | µm | *p = 20.00%, q = 80.00%* |
| **Warnings** | | | |
| Rc: No motifs were found. | | | |

**FIGURE S13** | Full report of confocal metrology of downward fluorescence-immersion mode mode (at QX) of IP-Visio microlens using 100x objective lens.

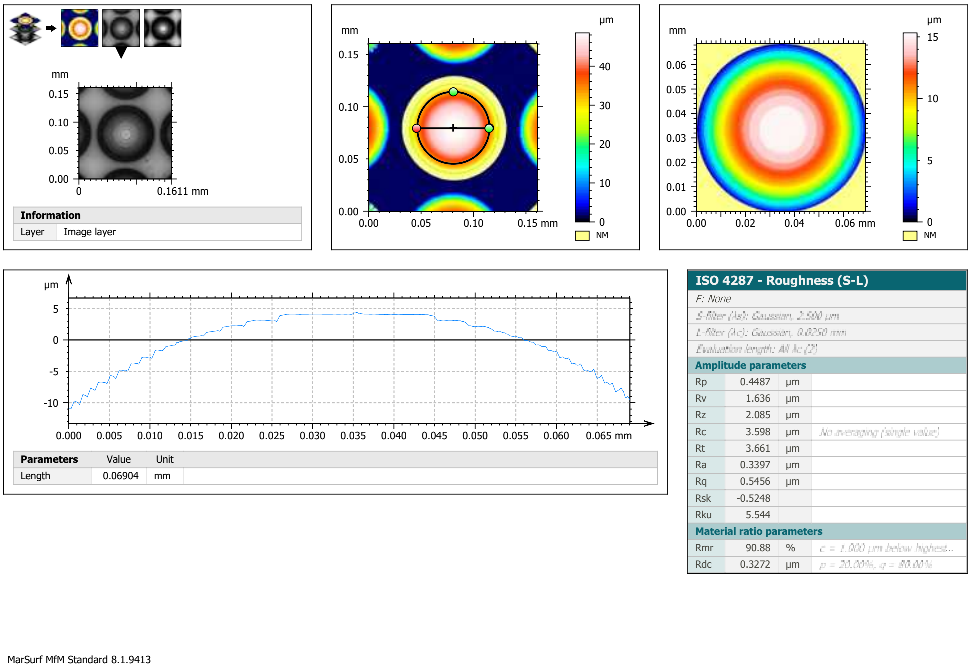

| **Information** | |
|---|---|
| Layer | Image layer |

| **Parameters** | Value | Unit |
|---|---|---|
| Length | 0.06904 | mm |

| **ISO 4287 - Roughness (S-L)** | | | |
|---|---|---|---|
| *F: None* | | | |
| *S-filter (λs): Gaussian, 2.500 µm* | | | |
| *L-filter (λc): Gaussian, 0.0250 mm* | | | |
| *Evaluation length: All λc (2)* | | | |
| **Amplitude parameters** | | | |
| Rp | 0.4487 | µm | |
| Rv | 1.636 | µm | |
| Rz | 2.085 | µm | |
| Rc | 3.598 | µm | *No averaging (single value)* |
| Rt | 3.661 | µm | |
| Ra | 0.3397 | µm | |
| Rq | 0.5456 | µm | |
| Rsk | -0.5248 | | |
| Rku | 5.544 | | |
| **Material ratio parameters** | | | |
| Rmr | 90.88 | % | *c = 1.000 µm below highest...* |
| Rdc | 0.3272 | µm | *p = 20.00%, q = 80.00%* |

**FIGURE S14 |** Full report of confocal metrology of downward oil-immersion mode (at QX) of IP-S microlens using 100x objective lens.

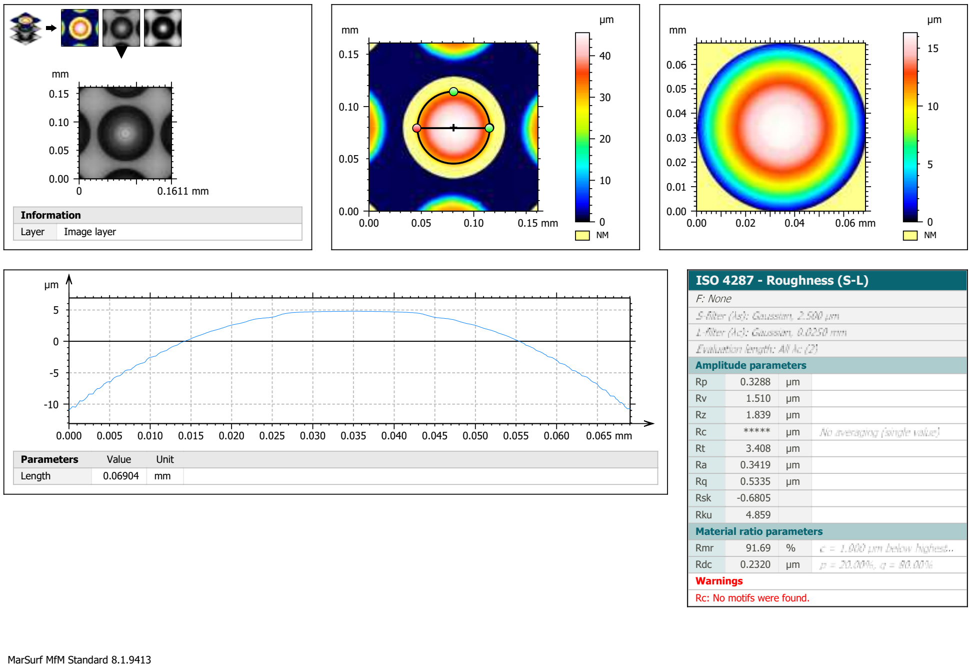

| **Information** | |
|---|---|
| Layer | Image layer |

| **Parameters** | Value | Unit |
|---|---|---|
| Length | 0.06904 | mm |

| **ISO 4287 - Roughness (S-L)** | | | |
|---|---|---|---|
| *F: None* | | | |
| *S-filter (λs): Gaussian, 2.500 µm* | | | |
| *L-filter (λc): Gaussian, 0.0250 mm* | | | |
| *Evaluation length: All λc (2)* | | | |
| **Amplitude parameters** | | | |
| Rp | 0.3288 | µm | |
| Rv | 1.510 | µm | |
| Rz | 1.839 | µm | |
| Rc | ***** | µm | *No averaging (single value)* |
| Rt | 3.408 | µm | |
| Ra | 0.3419 | µm | |
| Rq | 0.5335 | µm | |
| Rsk | -0.6805 | | |
| Rku | 4.859 | | |
| **Material ratio parameters** | | | |
| Rmr | 91.69 | % | *c = 1.000 µm below highest...* |
| Rdc | 0.2320 | µm | *p = 20.00%, q = 80.00%* |
| **Warnings** | | | |
| Rc: No motifs were found. | | | |

**FIGURE S15 |** Full report of confocal metrology of downward oil-immersion mode (at QX) of IP-Visio microlens using 100x objective lens.

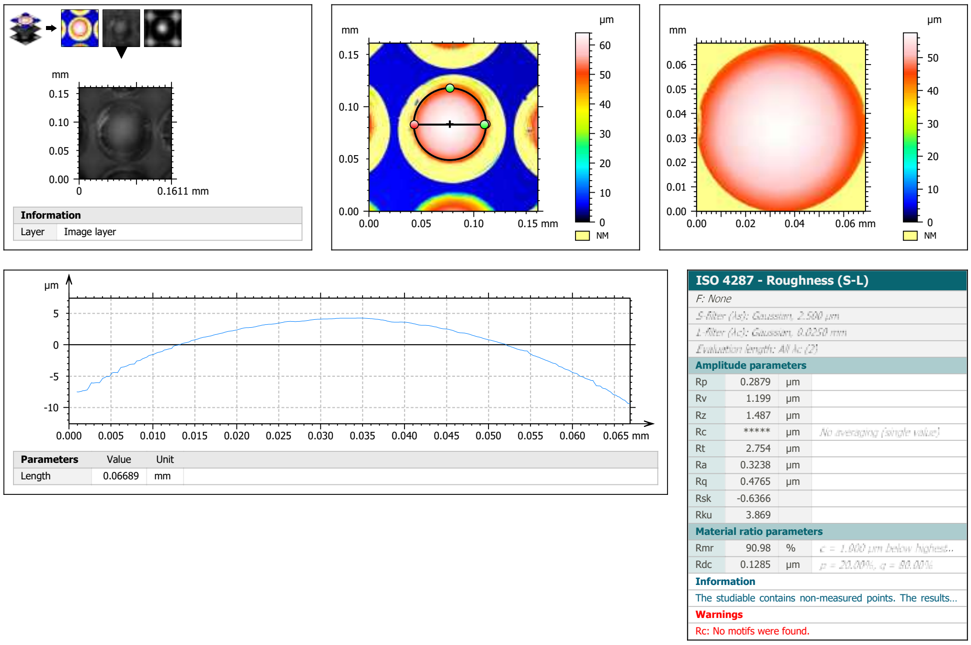

| **Information** | |
|---|---|
| Layer | Image layer |

| **Parameters** | Value | Unit |
|---|---|---|
| Length | 0.06689 | mm |

| **ISO 4287 - Roughness (S-L)** | | | |
|---|---|---|---|
| *F: None* | | | |
| *S-filter (λs): Gaussian, 2.500 µm* | | | |
| *L-filter (λc): Gaussian, 0.0250 mm* | | | |
| *Evaluation length: All λc (2)* | | | |
| **Amplitude parameters** | | | |
| Rp | 0.2879 | µm | |
| Rv | 1.199 | µm | |
| Rz | 1.487 | µm | |
| Rc | ***** | µm | *No averaging (single value)* |
| Rt | 2.754 | µm | |
| Ra | 0.3238 | µm | |
| Rq | 0.4765 | µm | |
| Rsk | -0.6366 | | |
| Rku | 3.869 | | |
| **Material ratio parameters** | | | |
| Rmr | 90.98 | % | *c = 1.000 µm below highest...* |
| Rdc | 0.1285 | µm | *p = 20.00%, q = 80.00%* |
| **Information** | | | |
| The studiable contains non-measured points. The results... | | | |
| **Warnings** | | | |
| Rc: No motifs were found. | | | |

MarSurf MfM Standard 8.1.9413

**FIGURE S16 |** Full report of confocal metrology of oil-immersion mode (at PPGT) of IP-S microlens using 100x objective lens.

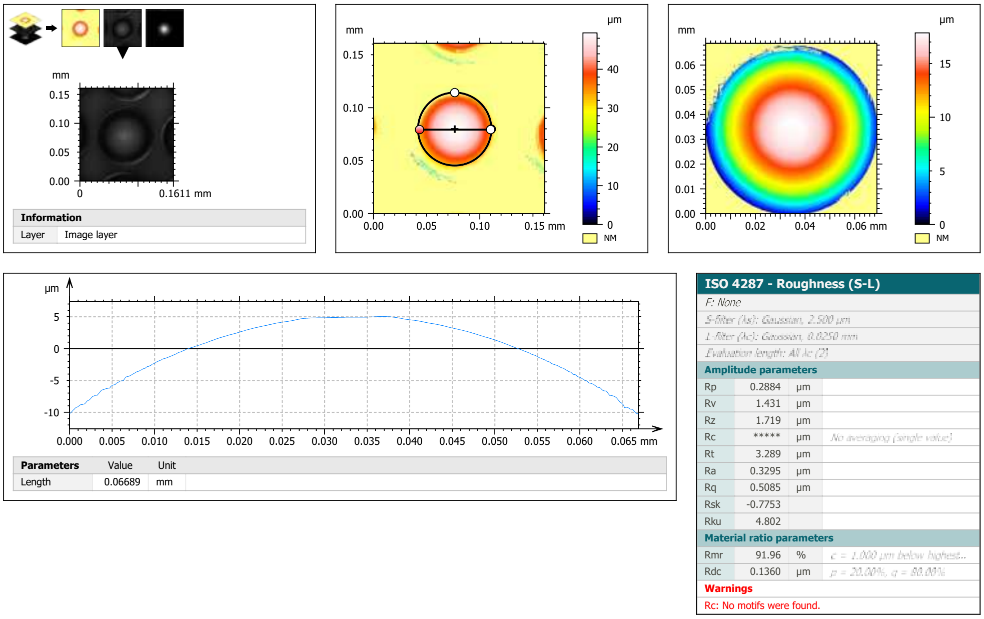

| **Information** | |
|---|---|
| Layer | Image layer |

| **Parameters** | Value | Unit |
|---|---|---|
| Length | 0.06689 | mm |

| **ISO 4287 - Roughness (S-L)** | | | |
|---|---|---|---|
| *F: None* | | | |
| *S-filter (λs): Gaussian, 2.500 µm* | | | |
| *L-filter (λc): Gaussian, 0.0250 mm* | | | |
| *Evaluation length: All λc (2)* | | | |
| **Amplitude parameters** | | | |
| Rp | 0.2884 | µm | |
| Rv | 1.431 | µm | |
| Rz | 1.719 | µm | |
| Rc | ***** | µm | *No averaging (single value)* |
| Rt | 3.289 | µm | |
| Ra | 0.3295 | µm | |
| Rq | 0.5085 | µm | |
| Rsk | -0.7753 | | |
| Rku | 4.802 | | |
| **Material ratio parameters** | | | |
| Rmr | 91.96 | % | *c = 1.000 µm below highest...* |
| Rdc | 0.1360 | µm | *p = 20.00%, q = 80.00%* |
| **Warnings** | | | |
| Rc: No motifs were found. | | | |

MarSurf MfM Standard 8.1.9413

**FIGURE S17 |** Full report of confocal metrology of oil-immersion mode (at PPGT) of IP-Visio microlens using 100x objective lens.

### Comparison of Microlenses in Standard Oil-Immersion Mode and Fluorescence-Immersion Mode for PPGT Printing and Downward Oil-/Fluorescence-Immersion Mode in QX

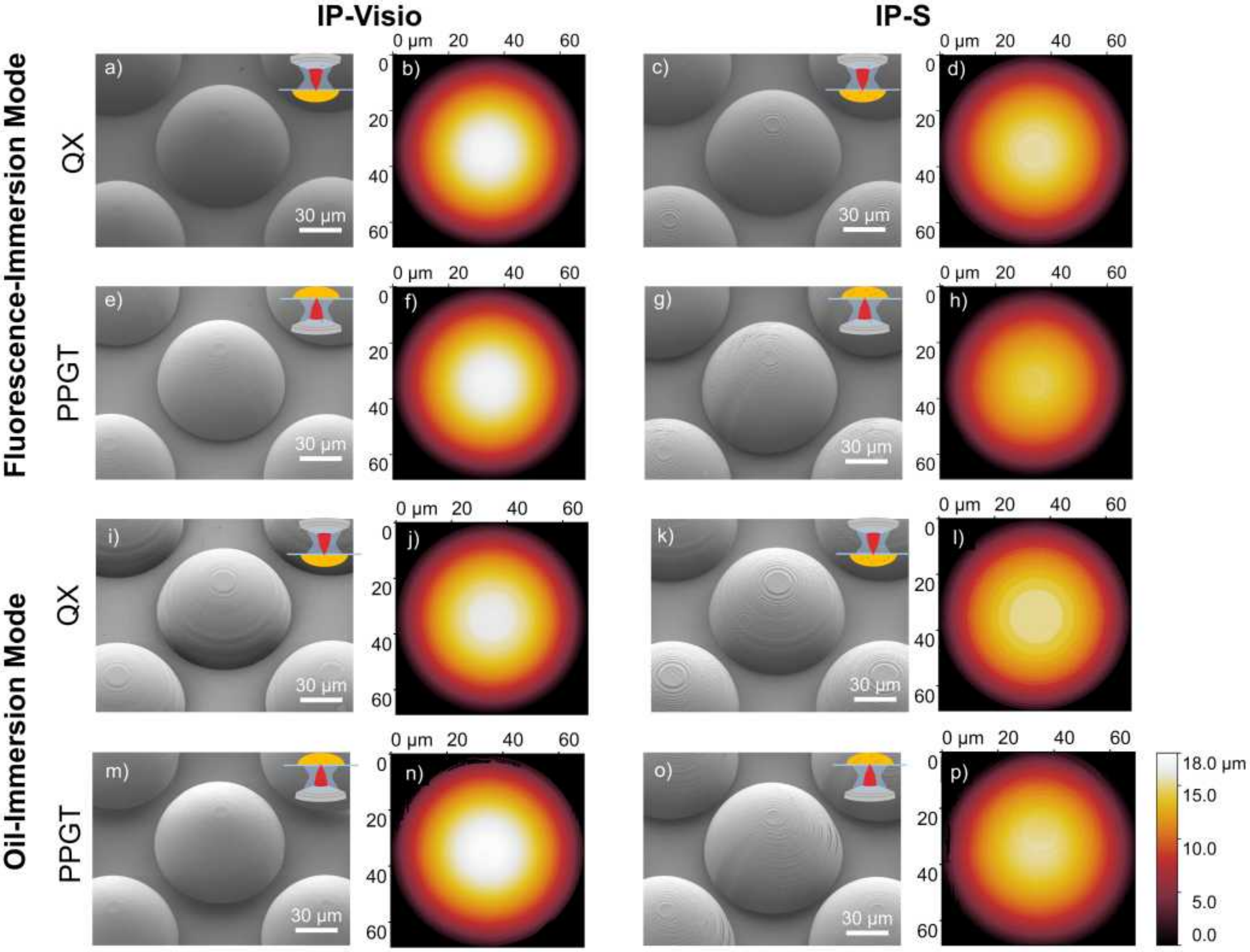

**FIGURE S18** | Comparison of microlenses in standard oil-immersion mode for PPGT printing and downward oil/fluorescence-immersion mode in QX. Micrographs are bundled by resin (IP-Visio and IP-S) and method (Standard PPGT/QX oil-immersion mode, oil-immersion mode and PPGT/QX downward fluorescence-immersion mode). (a), (c), (e), and (g), (i) (k) (m) and (o) show SEM micrographs. (b), (d), (f) and (h), (j), (l), (n) and (p) show confocal metrology scans. (a) to (h) are fabricated in downward fluorescence-immersion mode mode. (i) to (p) are fabricated in oil-immersion mode.

### Comparison of Pillar Arrays in Standard Oil-Immersion Mode and Fluorescence-Immersion Mode for PPGT Printing and Downward Oil-/Fluorescence-Immersion Mode in QX

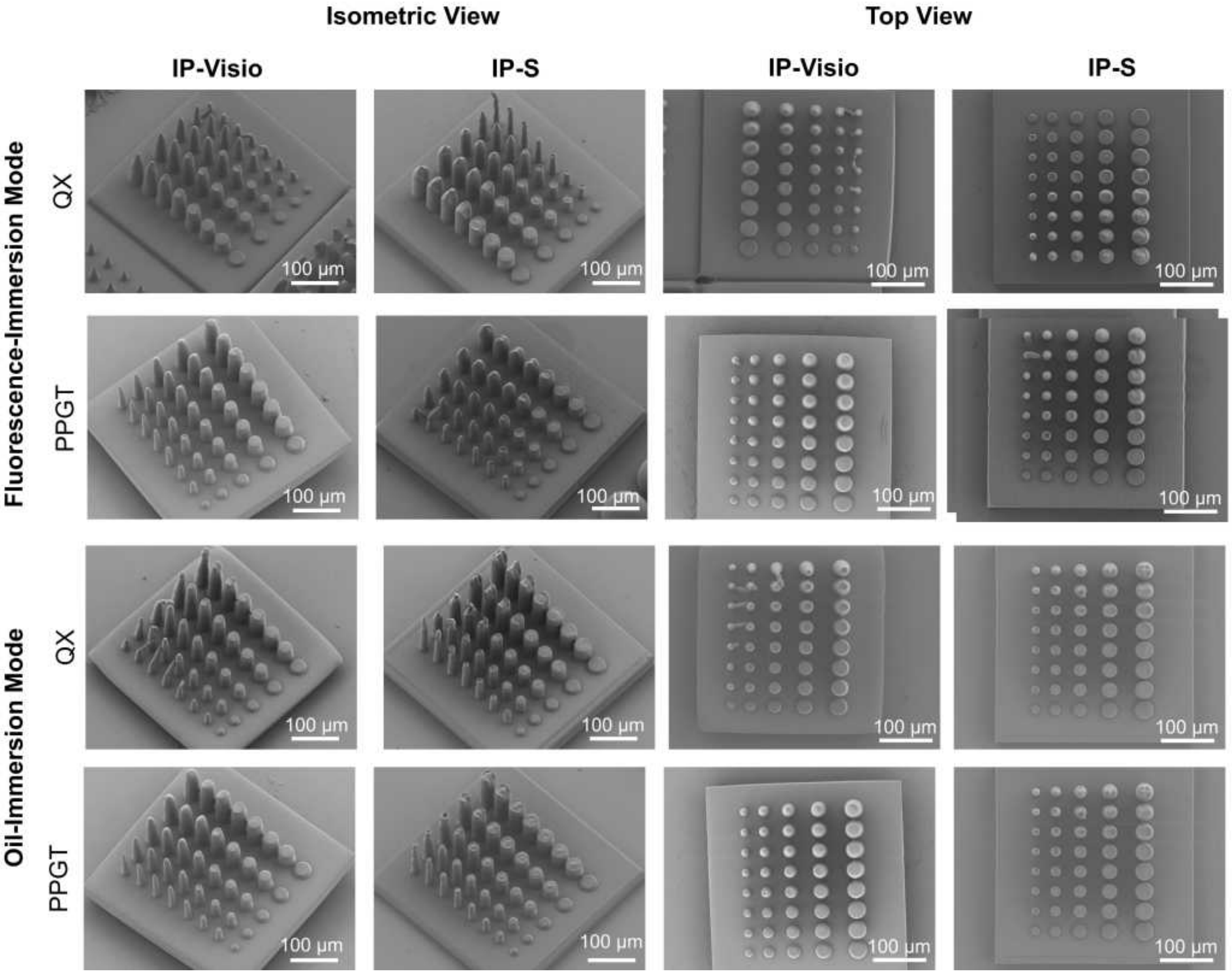

**FIGURE S19** | Relative shape accuracy SEM micrographs used for evaluation.

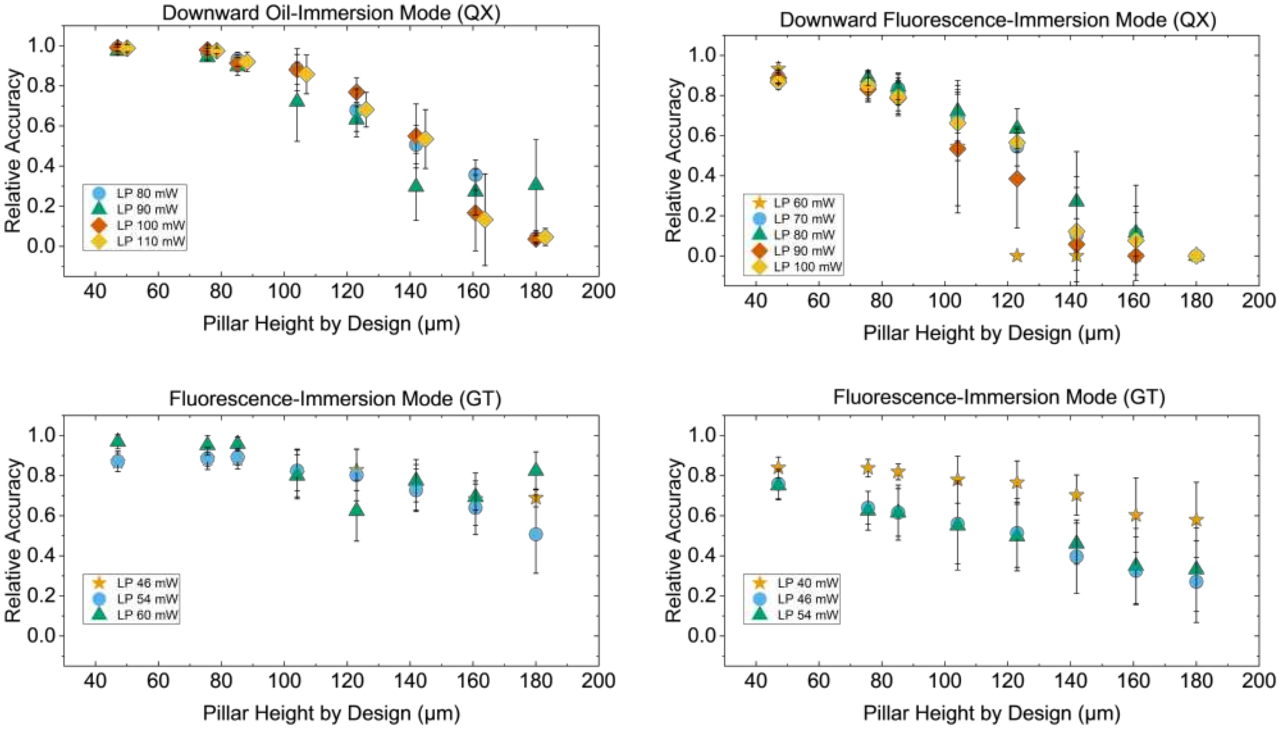

**FIGURE S20** | Relative accuracy laser power variation for all investigated methods for IP-S resin.

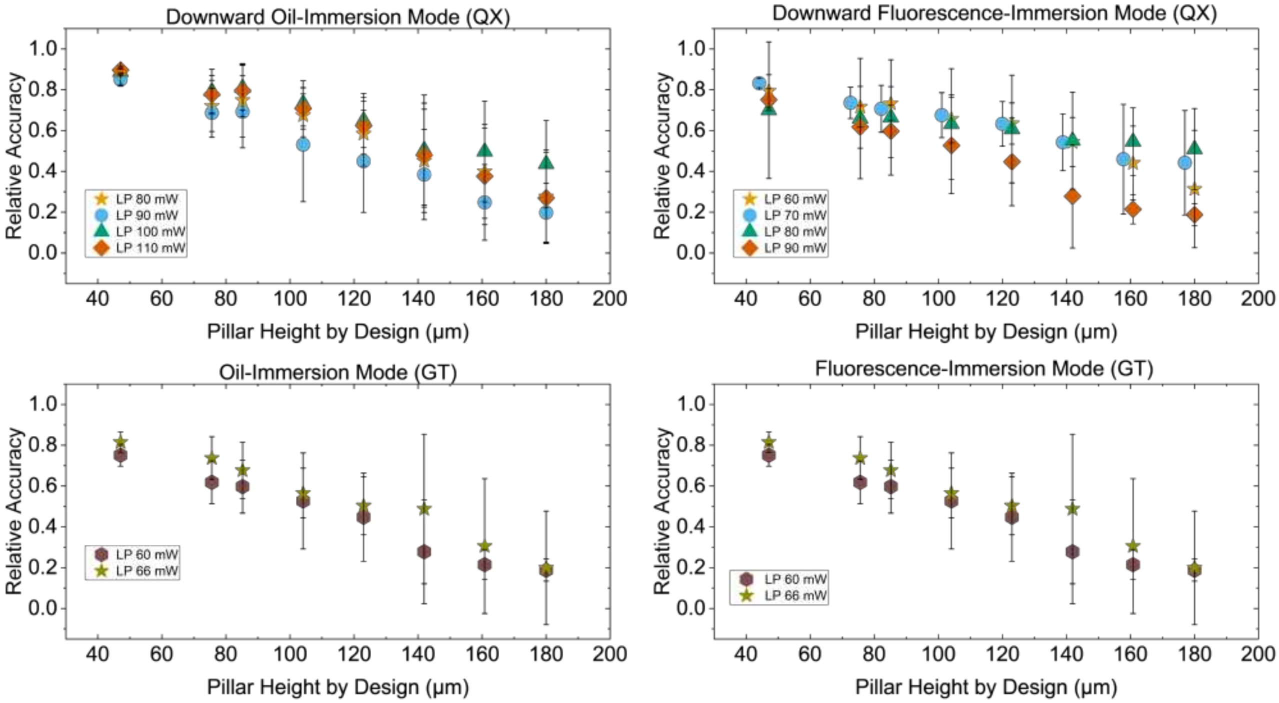

**FIGURE S21** | Relative accuracy laser power variation for all investigated methods for IP-Visio resin.

### Demonstration of Other 3D Models or Resins

#### Upward Oil-Immersion Mode at Quantum X using HydroBio INX® N400

To demonstrate the wide range of usability of the proposed upward oil-immersion mode, the printing of a commercially available hydrogel is presented below. HydroBio INX® N400 (BIO INX, Belgium) was prepared as described in the manufacturers manual and loaded into a Quantum X Shape 2PP printer as described within this paper. A quick transfer of the otherwise gelling resin was achieved by preheating the glass slides to 37 °C on a hotplate. The resin was successfully printed in the upward oil-immersion mode using automatic interface finding when sealed with a #0 slide. Figure S22a shows a snapshot of the micro needle arrays (design base diameters of 7.5, 11.25 and 15 μm and heights of 18.75, 37.5, 56.25 and 75 μm) prints after printing. Microneedles were printed with a laser power of 120 mW, a scan speed of 80 mm/s and the hatching distance was set to 0.14 μm, and the slicing distance to 0.4 μm. Following development in 37 °C warm phosphate-buffered saline (Sigma Aldrich, USA), the respective confocal images were obtained on a Fluoview FV4000 Confocal Laser Scanning microscope (Evident Corporation, Japan) with the autofluorescence of the N400 hydrogel material. The laser excitation wavelength of 488 nm and the emission wavelength of 513 nm were used for the acquisition. Images were further processed on Imaris v10.2.0 (Oxford Instruments, UK) using the deconvolution feature. (S22b).

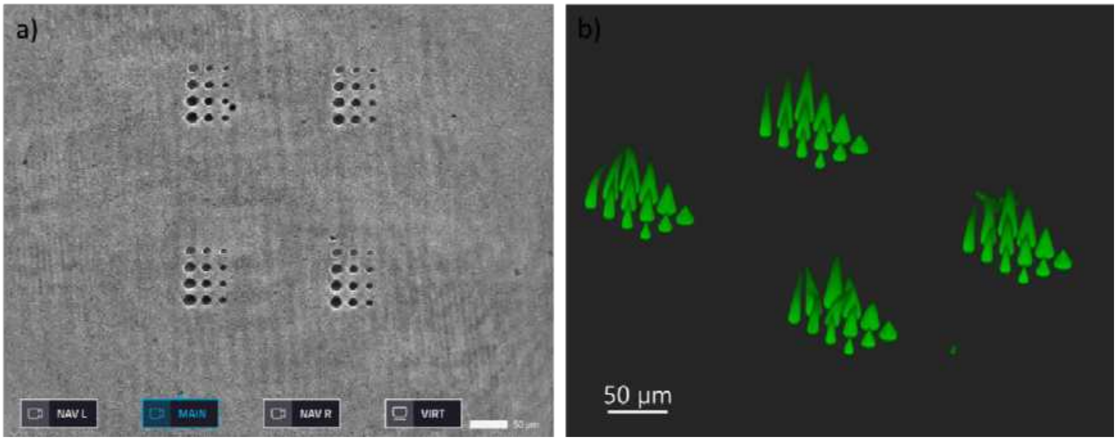

**FIGURE S22** | Printing of the biocompatible, commercial resin HydroBio INX® N400 without heating inside the upward oil-immersion mode. (a) Snapshot from the QX system camera. (b) Deconvolution of confocal imaging of the respective N400 structures (needle design height: 75 μm).

#### Downward Fluorescence-Immersion Mode at Quantum X using IP-Visio

Various test structures were printed to evaluate the downward fluorescence-immersion mode the resin using IP-Visio, including rectangular and needle-shaped pillar arrays on bases, an overhanging bridge, and the KIT logo (S23).

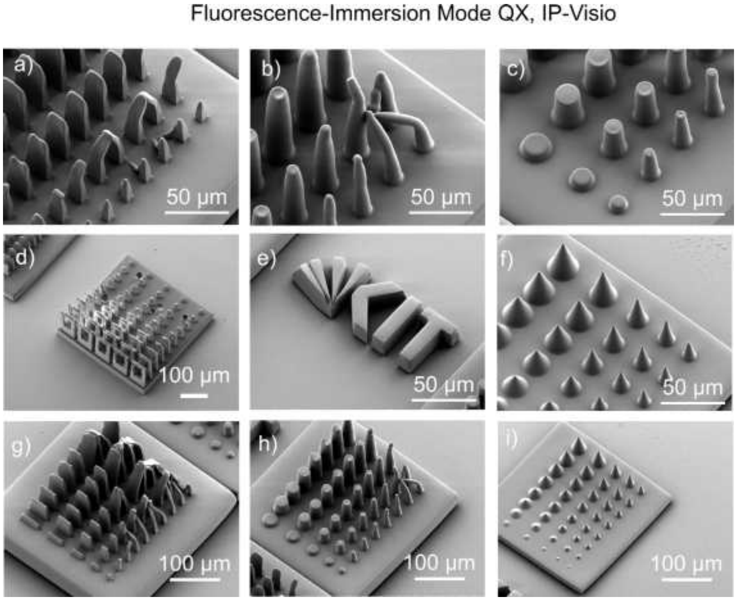

**FIGURE S23** | Studies for structure choice of downward fluorescence-immersion mode printed with IP-Visio resin. (a) Rectangular pillar arrays on base, (b-c) pillar array on base, (d) overhanging bridge on base, (e) KIT logo, (f) needle array on base, (g) rectangular pillar array, (h) pillar array on base, (i) needle array on base.

#### Downward Fluorescence-Immersion Mode at Quantum X using IP-S

Various test structures were printed to evaluate the downward fluorescence-immersion mode the resin using IP-S, including rectangular and needle-shaped pillar arrays on bases, and the KIT and Heidelberg University logo (S24).

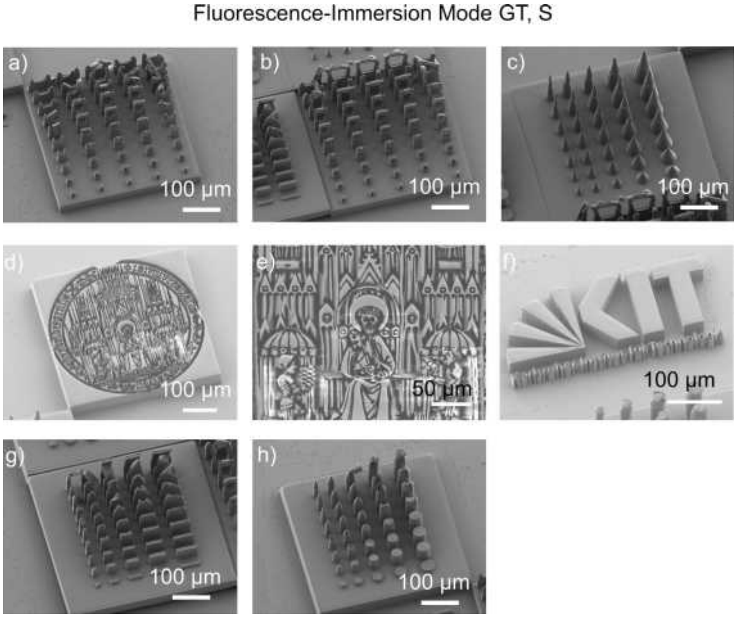

**FIGURE S24** | Studies for structure choice of downward fluorescence-immersion mode printed with IP-S resin. (a-b) Rectangular pillar arrays on base, (c) needle array on base, (d-e) logo of Heidelberg University, (f) KIT logo, (g) rectangular pillar array, (h) pillar array on base.

### Silanization Procedure

#### Silanization Procedures used for Slides for PEGDA Printing

1. The glass substrates were cleaned in an ultrasonic bath with isopropanol and acetone for each 3 and 5 minutes respectively.
2. The substrates were then dried with a nitrogen gun.
3. The substrates were placed in a plasma chamber (GigaBatch 310M, TePla, Germany) for 30 minutes in $O_2$ at a pressure of 0.5 mbar and 200 W.
4. The substrates were then placed into a teflon holder and treated with 3-(trimethoxysilyl)propyl methacrylate (TMSPM) (4 mM in toluene) over night and protected from light.
5. The substrates were then dipped into toluene and acetone and dried with a nitrogen gun.
6. After baking the slides for 2 hours at 80 °C the silanized substrates were kept in petri dishes and stored under an argon atmosphere, protected from light, and refrigerated until used.

#### Silanization Procedures used for Slides for IP-S and IP-Visio Printing

1. The glass substrates were cleaned in an ultrasonic bath in the following order:
   (a) 5 minutes acetone (VWR Chemicals, USA)
   (b) 5 minutes isopropanol (VWR Chemicals, USA)
2. The substrates were dried with a nitrogen gun until no residue is observed.
3. The substrates were placed in a plasma chamber (PlasmaFlecto 30, Plasma Technologies, Germany) for 5 minutes in a 100% oxygen environment at a pressure of 0.3 mbar.
4. The substrates were treated with an APTES (3- aminopropyltriethoxysilane, Thermo Scientific, USA) solution (Anhydrous Ethanol 100 mL, VWR Chemicals, USA; 1 mL APTES (Sigma Aldrich, USA); 6 mL diluted 1:10 glacial acetic acid (Sigma Aldrich, USA) for 15 minutes.
5. The substrates were washed with EtOH (VWR Chemicals) and placed on a hotplate (VWR Hotplate VHP C4 2 2000, USA) for 5 minutes to dry the substrate.
6. The substrates were stored in sample boxes in a cleanroom environment until used.

### ORCID-iDs of Authors (Alphabetically)

| Name | ORCID ID |
| --- | --- |
| Jasmin Aghassi-Hagmann | 0000-0003-0348-041X |
| Simon Binder | 0000-0001-9441-0366 |
| Gaurav Dave | 0009-0008-5468-8951 |
| Uli Lemmer | 0000-0001-9892-329X |
| Nils W. Rosemann | 0000-0002-7663-0397 |
| Målin Schmidt | 0009-0002-8952-6596 |
| Christine Selhuber-Unkel | 0000-0002-5051-4822 |
| Zeynab Tavasolyzadeh | 0009-0000-3595-7716 |
| Orlando Torres Perales | 0009-0005-0593-873X |
